# The geometry of the human structural connectome ages later than its magnitude

**DOI:** 10.64898/2026.12.03.771033

**Authors:** Rodrigo Debona, Roger Walz

## Abstract

White matter declines across adult life, and the structural connectome becomes less connected and less integrated. Because most network measures depend on how much connection there is, it remains unclear whether the organisation of the connectome changes beyond the loss of white matter itself. Ollivier–Ricci curvature, which compares the neighbourhoods of two regions by optimal transport and is unchanged when all connection weights are scaled, offers a way to separate the two. In 607 adults aged 19 to 88 years from the Cam-CAN cohort, we split each tractogram edge by edge into two disjoint halves, estimated fibre bundle capacity from one half and curvature from the other on a fixed, age-balanced set of region pairs, and modelled age effects with Bayesian penalised splines. Mean curvature was stable until about 60 years and declined thereafter (−0.71 SD between 25 and 80 years, 95% HDI −0.97 to −0.45; Hedges’ *g* between the oldest and youngest deciles −1.00). Most of the decline passed through shorter mean fibre length, a proxy for the reach of the tractogram (−0.92 SD), whereas lower fibre bundle capacity and white-matter volume partly offset it; a direct component remained (−0.28 SD) and was concentrated after 65 years. Curvature reached the midpoint of its change 16.5 years (8.2 to 24.0) after fibre bundle capacity, and its trajectory was not a rescaled copy of that of magnitude. Pairs connected in nearly every participant kept their curvature, and the decline concentrated on salience-network, visual and limbic relations. The local geometry of the structural connectome thus appears to change later than its magnitude, largely as direct connections are lost.

## 1 Introduction

White matter changes across adult life in ways that are now well charted. Its volume peaks near the end of the third decade and declines faster after about 50 years [1]; fractional anisotropy follows a similar arc, peaking in young adulthood and declining at an accelerating rate in later life [2–4]; fibre density and cross-section decrease across many tracts [5]; and the microstructural changes of older adults become increasingly shared across tracts [6]. Seen as a network, the structural connectome of older adults shows lower overall connectivity, fewer recovered connections and a weaker integration of its hubs [7–9], and its modules come to be distinguished by strong rather than dense internal connections [10].

These two bodies of work describe the same process at different levels, and how they relate is not straightforward. Most network measures depend on the number and strength of connections, so a loss of white matter would be expected to change them even if the arrangement of the remaining connections were preserved. Common analysis choices sharpen this dependence: thresholding can turn differences in overall connectivity into apparent differences in topology [11], and the measures obtained from structural connectomes vary with the threshold and weighting applied [12]. A lower efficiency or modularity in older adults may therefore reflect a reorganised connectome, a thinner version of the same organisation, or both. Telling these apart calls for a measure of organisation that does not move when connection magnitude is simply scaled, and for a measure of magnitude obtained independently of it.

Discrete Ricci curvature provides a measure of this kind. Ollivier–Ricci curvature compares the neighbourhoods of two nodes by the cost of transporting one onto the other: when the neighbourhoods overlap, as within a densely interconnected cluster, transport is cheap and curvature is positive; when the two nodes are joined only through a bridge, transport is costly and curvature is negative [13]. On a weighted graph whose edge lengths are the inverse of the weights, multiplying every weight by the same constant leaves curvature unchanged, so the measure describes how connections are arranged around a pair of regions rather than how strong they are overall. In brain networks, curvature has been related to the robustness of structural connectivity and found to differ between children and older adults [14, 15], it captures the multiscale organisation of networks [16], and in functional networks it was higher in older than in younger adults [17]. How the curvature of the weighted structural connectome changes across the adult lifespan, and how that change relates to the loss of white matter, has not been examined in a large sample.

Addressing this question brings together two lines of work that have developed largely apart. Quantitative tractography can now estimate the amount of white matter connecting two regions on a scale that is comparable across people, through fibre bundle capacity [18, 19], while Ricci geometry describes how those connections are arranged. Joining them raises two practical difficulties. When magnitude and curvature are computed from the same streamlines, they share sampling error, and part of any association between them could be built in. In addition, curvature is read on pairs of regions, and the set of pairs has to be comparable across people whose connectomes differ in density; distance-dependent consensus offers a group set that keeps the length distribution of individual connectomes [20].

Here we asked whether the Ollivier–Ricci curvature of the structural connectome varies with age beyond what connection magnitude explains. In 607 adults aged 19 to 88 years from the Cam-CAN cohort [21, 22], magnitude and curvature were estimated from disjoint halves of each tractogram, and curvature was read on a fixed, age-balanced set of region pairs. We expected mean curvature to change with age, without assuming a direction, and expected part of that change to remain once fibre bundle capacity, white-matter volume and fibre length were taken into account. We further expected the age trajectory of curvature not to be a rescaled copy of the trajectory of fibre bundle capacity, so that the two would reach the midpoint of their change at different ages. Bayesian models estimated the total effect of age, its direct and indirect components and the shape of both trajectories, and the spatial distribution of the effect across parcels and canonical networks was described.

## 2 Methods

### 2.1 Overview

The analysis couples two lines of work that are usually kept apart: quantitative tractography, which estimates how much white matter connects two regions, and discrete Ricci geometry, which describes how far the neighbourhoods of two regions overlap. Figure 1 summarises the data flow. Each participant’s tractogram was filtered to edges carried by at least two streamlines and split, edge by edge, into two disjoint halves, each with its own SIFT2 fit. One half supplied the magnitude of the connectome (fibre bundle capacity) and the group set of region pairs on which curvature was read; the other half supplied the Ollivier–Ricci curvature of the dense weighted graph. Because the two quantities came from different streamlines, the sampling error of one did not enter the other. Bayesian models then estimated the total effect of age on mean curvature, its direct and indirect components through magnitude, white-matter volume and fibre length, and whether the age trajectory of curvature could be reduced to a rescaled copy of the trajectory of magnitude. Spatial maps were reported descriptively.

**Figure 1:**
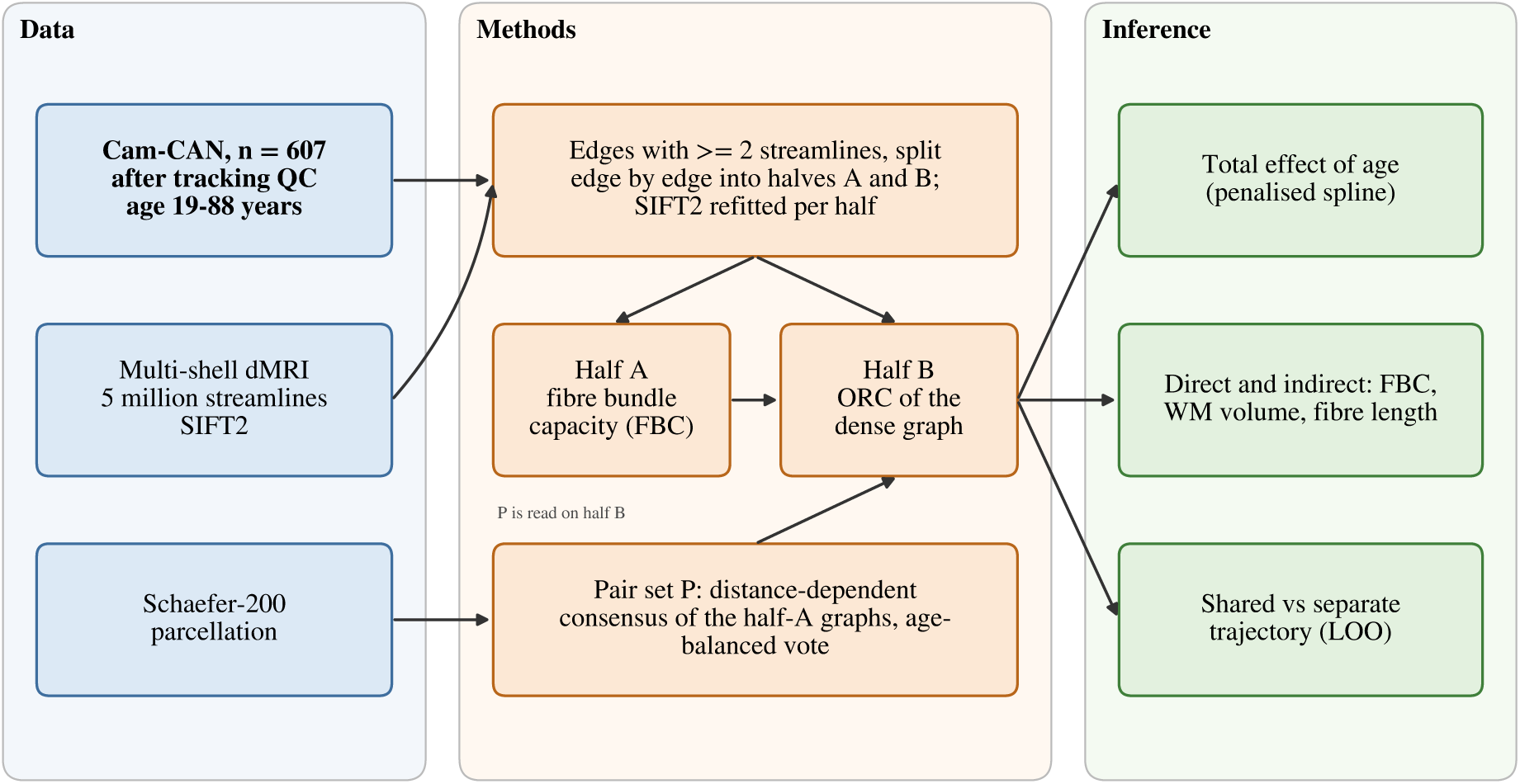
Study design. After a tracking quality control, every tractogram was filtered to edges supported by at least two streamlines and split, edge by edge, into two disjoint halves with their own SIFT2 fits. Half A provided the magnitude of the connectome (fibre bundle capacity, FBC) and the group pair set; half B provided the Ollivier–Ricci curvature (ORC) of the dense weighted graph, read on the pair set. Bayesian models estimated the total effect of age, its direct component and the indirect components through FBC, white-matter (WM) volume and mean fibre length, and whether curvature follows the trajectory of magnitude.

### 2.2 Participants

Data came from the Cambridge Centre for Ageing and Neuroscience (Cam-CAN) cohort, a population-derived sample of healthy adults [21, 22]. The study was approved by the Cambridgeshire 2 Research Ethics Committee (reference 10/H0308/50) and all participants gave written informed consent. Of the 640 participants with diffusion data and a recorded age, 636 had complete tractography outputs. A tracking quality control excluded participants whose fraction of streamlines assigned to a pair of cortical parcels lay more than three robust standard deviations below the value expected for their age (Annex A, section A2). The analysed sample comprised 607 adults aged 19 to 88 years (309 women).

### 2.3 Image processing and connectome construction

Diffusion-weighted images (b = 1000 and 2000 s/mm^2^, 30 directions each, three b = 0 volumes, 2-mm isotropic voxels) and T1-weighted images were acquired on two 3T Siemens TIM Trio scanners at the same site [22]. Diffusion data were denoised and corrected for Gibbs ringing, motion, eddy currents, susceptibility distortion and bias field. Fibre orientation distributions were estimated by multi-shell multi-tissue constrained spherical deconvolution [23], and five million streamlines were generated with anatomically constrained tractography [24] in MRtrix3 [25] and weighted with SIFT2 [18]. Cortical nodes were the 200 parcels of the Schaefer atlas, grouped into seven canonical networks [26, 27], defined on each participant’s FreeSurfer reconstruction [28] and brought to diffusion space with a rigid (six degrees of freedom) transform estimated between the T1-weighted and diffusion images. Acquisition parameters, software versions and the full processing chain are given in Annex A, section A1.

### 2.4 Split-half connectomes and magnitude

Each streamline was assigned to the pair of parcels containing its endpoints. Edges carried by a single streamline (17% of non-zero edges, 0.07% of the SIFT2 weight) were removed, because they cannot be divided between two halves. Within every remaining edge, streamlines were placed in random order and allocated alternately to halves A and B; unassigned streamlines were allocated at random. SIFT2 was then refitted on each half with the original fibre orientation distributions and tissue segmentation (Annex A, section A3). Half A provided three participant-level quantities: the fibre bundle capacity,

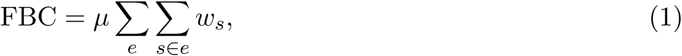

where *w_s_* are the SIFT2 weights of the streamlines of edge *e* and *µ* is the proportionality coefficient of the fit [19]; the fibre length, defined as the mean streamline length of each edge averaged over edges with the half-A edge weights; and, for the complementary analyses, the mean fractional anisotropy of the streamlines weighted by their SIFT2 weights. Half B provided the weighted connectome on which curvature was computed. Fibre bundle capacity agreed almost perfectly between halves (split-half *r* = 0.99999), so measurement error in it was negligible. Cerebral white-matter volume was taken from the FreeSurfer segmentation.

### 2.5 Evaluation pair set

Curvature was read on a fixed set of region pairs, common to all participants. The set was built from the binary half-A connectomes with the distance-dependent consensus of Betzel et al. [20], which retains, within bins of Euclidean distance and separately for intra- and inter-hemispheric pairs, the pairs most consistently present across participants, so that the group set keeps the length distribution of a typical individual connectome. To prevent any age range from dominating the vote, consistency was computed within each age decile and averaged across deciles; ties were broken by mean normalised weight. The resulting set (10,704 pairs) did not depend on age or curvature. A pair of the set need not be directly connected in a given participant, since curvature is defined for any pair of nodes of a connected weighted graph.

### 2.6 Ollivier–Ricci curvature

For each node *x* of the half-B graph with weights *w_xy_* and strength *s_x_* = Σ*_y_ w_xy_*, a lazy random walk placed mass *α* = 0.5 on *x* and distributed the rest over its neighbours in proportion to *w_xy_/s_x_*, defining a probability measure *m_x_*. The distance *d*(*x, y*) was the weighted shortest path with edge length 1*/w*. Curvature was

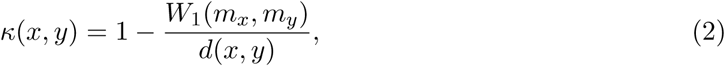

where *W*_1_ is the Wasserstein-1 distance between the two measures [13], computed exactly by linear optimal transport with POT [29]. Multiplying all weights by a constant leaves *m_x_* unchanged and scales *W*_1_ and *d* equally, so *κ* is invariant to the global magnitude of the connectome (verified numerically to 10^−15^). Curvature was computed for all pairs and averaged over the evaluation set to give each participant’s mean curvature; nodal curvature was the mean over the pairs of the set incident to a parcel, and network curvature the mean over the pairs linking two canonical networks.

### 2.7 Statistical models

All outcomes and continuous predictors were standardised. Each model used a Student-*t* likelihood, sex and scanner as covariates, and age as a cubic B-spline with ten basis functions and a second-order random-walk (P-spline) prior [30]; priors are listed in Annex A, section A4. Effects were expressed as the change of the posterior age function between two ages, in standard deviations of the outcome, and summarised by the posterior mean, the 95% highest density interval, the probability of direction and the proportion of the posterior inside a region of practical equivalence (ROPE) of *±*0.1 SD [31].

The total effect of age was the change of the age function of mean curvature between 25 and 80 years. Its contribution was assessed by the expected log predictive density of the model against a model with covariates only, estimated by Pareto-smoothed importance-sampling leave-one-out cross-validation [32], and by the Bayesian *R*^2^ of the whole model and of its age function.

Direct and indirect effects were estimated with a joint path model. Fibre bundle capacity (*F*), white-matter volume (*V*) and fibre length (*L*) each received their own age function, and curvature was modelled as

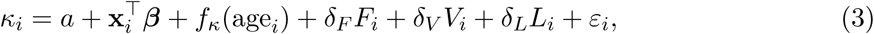

so that the change of *f_κ_* between two ages is the direct effect and *δ_j_* times the change of the age function of variable *j* is the indirect effect through it. Their sum, the implied total effect, was checked against the total-effect model. The decomposition was repeated for the windows 25 to 45, 45 to 65 and 65 to 85 years.

To ask whether curvature follows the trajectory of magnitude, a joint model of curvature and fibre bundle capacity in which curvature had its own age function was compared, by expected log predictive density on both outcomes, with a model in which curvature was an affine copy of the age function of fibre bundle capacity (intercept plus gain). For each posterior draw, the half-change age of a trajectory was the age at which half of its cumulative absolute change over the observed age range had accumulated; the difference between the half-change ages of curvature and fibre bundle capacity was evaluated against a ROPE of *±*5 years.

Models were fitted with the No-U-Turn sampler [33] in NumPyro [34] (four chains, 2,000 warm-up and 6,000 retained draws each, target acceptance 0.99). Convergence was assessed with R̂, bulk effective sample size and divergent transitions, and fit with posterior predictive checks by age tertile. As a model-free complement, Hedges’ *g* compared the oldest and youngest age deciles.

### 2.8 Spatial distribution

The spatial distribution of the age effect was described with Spearman correlations between age and curvature for the 200 parcels, the 28 network blocks (seven within-network and 21 between-network) and the pairs of the evaluation set, with the false discovery rate controlled separately at each level [35].

### 2.9 Post hoc test and complementary analyses

Two post hoc tests were added after the main results were known. The first, reported in the Results, refitted the total-effect model on the mean curvature of the pairs that were a direct edge in at least 99% of participants. The second, reported in Annex B, compared observed curvature with that of ten null graphs per participant that kept the binary topology and node strengths and redistributed the weights over the existing edges [36] (Annex A, section A5), and modelled the change of the excess of observed over null curvature as above. Two complementary analyses, also in Annex B, refitted the path model with streamline-weighted fractional anisotropy in place of fibre bundle capacity and refitted the total-effect model within terciles of pair distance.

## 3 Results

### 3.1 Participants and connectomes

Of the 640 participants with diffusion data, 636 had complete tractography outputs and 29 were excluded by the tracking quality control, all aged 68 years or older. The analysed sample comprised 607 adults aged 19 to 88 years (309 women; Table 1). From the youngest to the oldest decile, log fibre bundle capacity (FBC) decreased from 6.29 to 6.09, cerebral white-matter volume from 464 to 418 cm^3^ and mean fibre length from 39.3 to 34.0 mm. The evaluation pair set contained 10,704 pairs (6,982 intra-hemispheric and 3,722 inter-hemispheric; median Euclidean distance 65.6 mm). In a given participant, a median of 81.9% of these pairs were direct edges (range 23.1% to 93.4%), and this fraction decreased with age (*r* = −0.35).

**Table 1:** Participants by age decile. Values are mean (SD) unless stated. WM, cerebral white matter; fibre length, SIFT2-weighted mean streamline length; FBC, fibre bundle capacity of the half-A connectome (natural log); mean curvature over the evaluation pair set in the half-B connectome.

| Age band (years) | n | Female, n (%) | Scanner 1, n | Education (years) | WM volume (cm<sup>3</sup>) | Fibre length (mm) | log FBC | Mean *κ* |
|---|---|---|---|---|---|---|---|---|
| 19-29 | 60 | 35 (58) | 9 | 15.1 (2.4) | 464 (68) | 39.3 (3.5) | 6.29 (0.14) | 0.051 (0.006) |
| 29-36 | 61 | 34 (56) | 4 | 15.5 (2.0) | 474 (58) | 38.0 (3.2) | 6.30 (0.12) | 0.050 (0.005) |
| 36-42 | 61 | 25 (41) | 3 | 16.0 (1.8) | 484 (68) | 37.2 (3.8) | 6.32 (0.19) | 0.050 (0.005) |
| 42-48 | 61 | 34 (56) | 6 | 15.5 (2.2) | 489 (51) | 37.5 (3.2) | 6.30 (0.13) | 0.051 (0.005) |
| 48-54 | 58 | 34 (59) | 8 | 15.6 (2.3) | 464 (57) | 37.0 (2.8) | 6.26 (0.12) | 0.050 (0.005) |
| 54-61 | 63 | 26 (41) | 18 | 14.9 (2.7) | 480 (54) | 37.5 (2.2) | 6.24 (0.13) | 0.050 (0.005) |
| 61-66 | 58 | 31 (53) | 8 | 15.0 (2.8) | 460 (54) | 37.5 (2.8) | 6.19 (0.11) | 0.051 (0.006) |
| 67-73 | 63 | 27 (43) | 12 | 13.7 (3.3) | 438 (57) | 36.7 (3.0) | 6.14 (0.12) | 0.049 (0.007) |
| 73-80 | 61 | 31 (51) | 10 | 14.2 (3.3) | 427 (52) | 35.6 (3.2) | 6.12 (0.12) | 0.048 (0.007) |
| 80-88 | 61 | 32 (52) | 11 | 13.3 (3.2) | 418 (44) | 34.0 (3.0) | 6.09 (0.12) | 0.044 (0.008) |
| All | 607 | 309 (51) | 89 | 14.9 (2.8) | 460 (61) | 37.0 (3.3) | 6.22 (0.15) | 0.049 (0.006) |

Scanner 1 and scanner 2 are the two Siemens Trio units of the same site.

### 3.2 Curvature of the structural connectome decreases with age

Mean Ollivier–Ricci curvature over the pair set decreased with age (Fig. 2A). Between 25 and 80 years the age function changed by −0.71 SD (95% HDI −0.97 to −0.45; probability of direction 1.00; 0% of the posterior within the region of practical equivalence, ROPE, of *±*0.1 SD; Fig. 2B), or −0.0045 in raw units (cohort mean 0.049, SD 0.006). The age function was close to flat until about 60 years and declined thereafter (Fig. 2A, C). Adding the age function increased the expected log predictive density by 32.0 (SE 9.3) relative to a model with sex and scanner only (Fig. 2E); the age function accounted for a Bayesian *R*^2^ of 0.10 (whole model 0.19). Between the oldest (80 to 88 years, *n* = 61) and the youngest decile (19 to 29 years, *n* = 60), Hedges’ *g* was −1.00 (95% CI −1.38 to −0.62).

**Figure 2:**
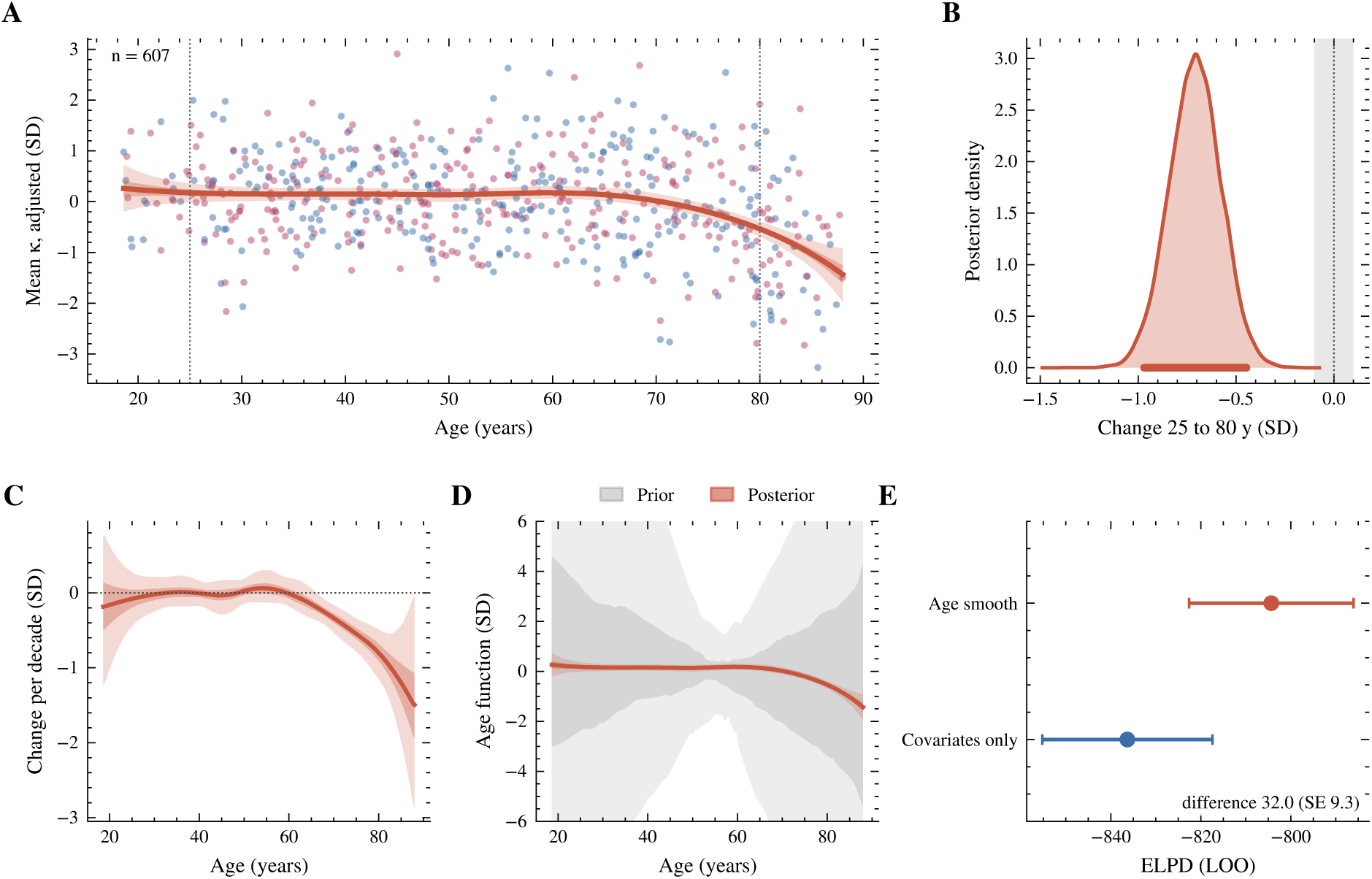
Total effect of age on the curvature of the structural connectome. (A) Mean curvature over the pair set, adjusted for sex and scanner and expressed in standard deviations, against age (points: participants, female in rose, male in blue); the line and bands are the posterior mean, 50% and 95% credible bands of the penalised-spline age function. Dotted lines mark the ages of the contrast. (B) Posterior of the change from 25 to 80 years with its 95% highest density interval; the grey band is the region of practical equivalence (*±*0.1 SD). (C) Rate of change per decade. (D) Prior (grey) and posterior (red) of the age function, 50% and 95% bands. (E) Expected log predictive density (leave-one-out) of the model with and without the age function; bars are standard errors.

Men had lower curvature than women (−0.56 SD, 95% HDI −0.70 to −0.42; Hedges’ *g* = −0.59, 95% CI −0.75 to −0.42), and participants scanned on scanner 1 had slightly lower curvature than those scanned on scanner 2 (−0.20 SD, −0.40 to −0.01; Table 2). The decrease with age was present in short, medium and long pairs (Supplementary Fig. B4).

**Table 2:** Posterior summaries of the age effect on mean curvature over the evaluation pair set. Changes are differences of the age function between the contrast ages in standard deviations of mean curvature; slopes are in SD per SD of the mediator.

| Parameter | Mean (SD) | 95% HDI | P(direction) | % in ROPE | R-hat | ESS bulk |
|---|---|---|---|---|---|---|
| Total change, 25 to 80 y | −0.71 (0.13) | [−0.97, −0.45] | 1.000 | 0.0 | - | - |
| Direct change | −0.28 (0.12) | [−0.49, −0.04] | 0.991 | 6.5 | - | - |
| Indirect change via FBC | 0.18 (0.06) | [0.06, 0.31] | 0.998 | 9.6 | - | - |
| Indirect change via WM volume | 0.26 (0.05) | [0.15, 0.37] | 1.000 | 0.0 | - | - |
| Indirect change via fibre length | −0.92 (0.11) | [−1.14, −0.71] | 1.000 | 0.0 | - | - |
| Total change, path model | −0.75 (0.14) | [−1.03, −0.47] | 1.000 | 0.0 | - | - |
| Slope of *κ* on FBC | −0.14 (0.05) | [−0.24, −0.05] | 0.998 | 19.0 | 1.000 | 28401 |
| Slope of *κ* on WM volume | −0.34 (0.05) | [−0.43, −0.24] | 1.000 | 0.0 | 1.000 | 24526 |
| Slope of *κ* on fibre length | 0.66 (0.03) | [0.60, 0.73] | 1.000 | 0.0 | 1.000 | 32632 |
| Male vs female | −0.56 (0.07) | [−0.70, −0.42] | 1.000 | 0.0 | - | - |
| Scanner 1 vs scanner 2 | −0.20 (0.10) | [−0.40, −0.01] | 0.978 | 15.8 | - | - |

ROPE: plus or minus 0.1 SD. FBC, fibre bundle capacity of the independent half-tractogram; WM, cerebral white matter; fibre length, SIFT2-weighted mean streamline length. Measurement error in fibre bundle capacity was negligible (split-half r = 0.99999). R-hat and ESS (bulk effective sample size) are reported for sampled parameters; derived quantities inherit them.

### 3.3 Direct and indirect effects of age

In the joint path model, the total change implied between 25 and 80 years was −0.75 SD (−1.03 to −0.47), consistent with the spline model (Fig. 3E; Table 2). The largest component passed through mean fibre length (−0.92 SD, −1.14 to −0.71). The components through FBC (+0.18 SD, 0.06 to 0.31) and white-matter volume (+0.26 SD, 0.15 to 0.37) were positive. At fixed FBC, white-matter volume and fibre length, the direct change was −0.28 SD (−0.49 to −0.04; probability of direction 0.99; 6.5% within the ROPE). Curvature increased with fibre length (slope 0.66 SD per SD, 0.60 to 0.73) and decreased with white-matter volume (−0.34, −0.43 to −0.24) and FBC (−0.14, −0.24 to −0.05; Fig. 3G). Between the oldest and the youngest decile, Hedges’ *g* was −1.63 (−2.04 to −1.22) for fibre length, −1.49 (−1.89 to −1.09) for FBC and −0.79 (−1.16 to −0.42) for white-matter volume (Fig. 3B–D).

**Figure 3:**
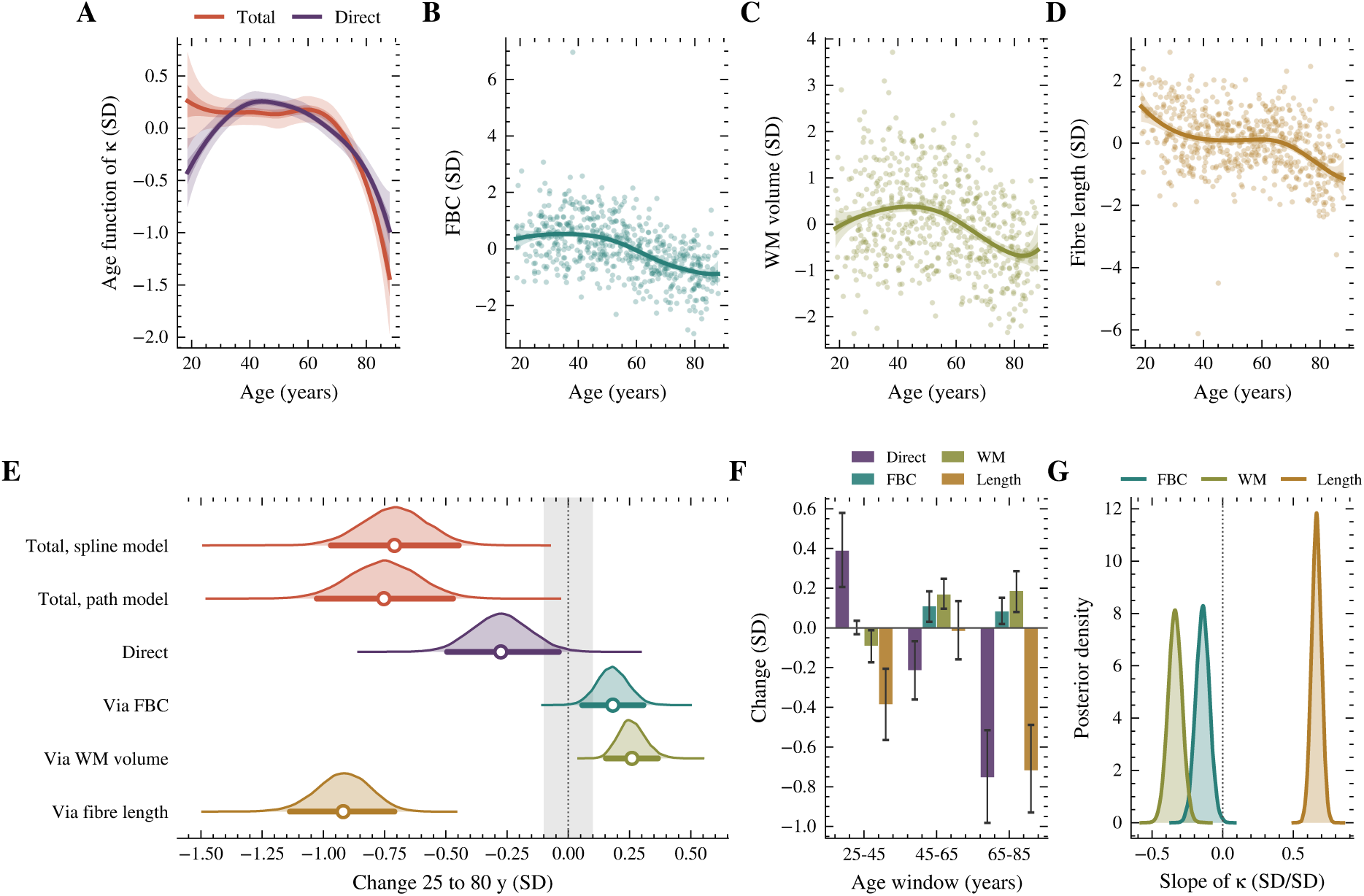
Direct and indirect effects of age. (A) Total age function of mean curvature and the direct age function at fixed fibre bundle capacity (FBC, independent half-tractogram), white-matter (WM) volume and mean fibre length. (B–D) Age functions of the three variables, with participants as points. (E) Posterior forest of the change from 25 to 80 years: total effect from the spline model and from the joint path model, direct effect and the indirect effects through each variable (dots: means; thick bars: 95% highest density intervals; grey band: region of practical equivalence). (F) The same decomposition by age window, with 95% highest density intervals. (G) Posteriors of the slopes of curvature on each variable. All quantities in standard deviations.

The decomposition differed between age windows (Table 3; Fig. 3F). Between 25 and 45 years, the implied total change was −0.08 SD (−0.35 to 0.18; 46% within the ROPE); a positive direct change (+0.39 SD, 0.21 to 0.58) and a negative change through fibre length (−0.38 SD, −0.56 to −0.21) were of similar size and opposite sign. Between 45 and 65 years, the implied total change was +0.05 SD (−0.16 to 0.26; 60% within the ROPE). Between 65 and 85 years, the implied total change was −1.20 SD (−1.52 to −0.89), with a direct change of −0.75 SD (−0.98 to −0.52) and a change through fibre length of −0.72 SD (−0.93 to −0.49).

**Table 3:** Decomposition of the age effect on mean curvature by age window. Direct: change of curvature at fixed fibre bundle capacity (FBC), white-matter volume and mean fibre length; indirect: change transmitted through each of them. Effects in standard deviations of mean curvature.

| Effect | Mean [95% HDI] (SD) | P(direction) | % in ROPE |
|---|---|---|---|
| *25 to 45* |  |  |  |
| Total (implied) | −0.08 [−0.35, 0.18] | 0.729 | 46.2 |
| Direct | 0.39 [0.21, 0.58] | 1.000 | 0.1 |
| Indirect via FBC | 0.00 [−0.03, 0.04] | 0.536 | 100.0 |
| Indirect via WM volume | −0.09 [−0.17, −0.01] | 0.989 | 62.6 |
| Indirect via fibre length | −0.38 [−0.56, −0.21] | 1.000 | 0.0 |
| *45 to 65* |  |  |  |
| Total (implied) | 0.05 [−0.16, 0.26] | 0.675 | 59.6 |
| Direct | −0.21 [−0.36, −0.07] | 0.997 | 6.5 |
| Indirect via FBC | 0.11 [0.03, 0.18] | 0.998 | 42.8 |
| Indirect via WM volume | 0.17 [0.10, 0.25] | 1.000 | 2.8 |
| Indirect via fibre length | −0.01 [−0.16, 0.14] | 0.580 | 80.7 |
| *65 to 85* |  |  |  |
| Total (implied) | −1.20 [−1.52, −0.89] | 1.000 | 0.0 |
| Direct | −0.75 [−0.98, −0.52] | 1.000 | 0.0 |
| Indirect via FBC | 0.08 [0.02, 0.15] | 0.998 | 71.2 |
| Indirect via WM volume | 0.19 [0.08, 0.29] | 1.000 | 4.4 |
| Indirect via fibre length | −0.72 [−0.93, −0.49] | 1.000 | 0.0 |

ROPE: plus or minus 0.1 SD. HDI: highest density interval.

### 3.4 Trajectory of curvature relative to magnitude

A model in which curvature and FBC followed separate age functions predicted the data better than a model in which curvature followed an affine copy of the FBC trajectory (difference in expected log predictive density 12.9, SE 5.9; Fig. 4E). Half of the total change of FBC had accumulated at 61.0 years (95% HDI 55.2 to 66.3) and half of that of curvature at 77.5 years (71.7 to 82.2), a difference of 16.5 years (8.2 to 24.0; 0.8% within a ROPE of *±*5 years; Fig. 4C, D). In the shared-shape model, the gain linking curvature to the FBC trajectory was 0.50 (0.33 to 0.66; Fig. 4F).

**Figure 4:**
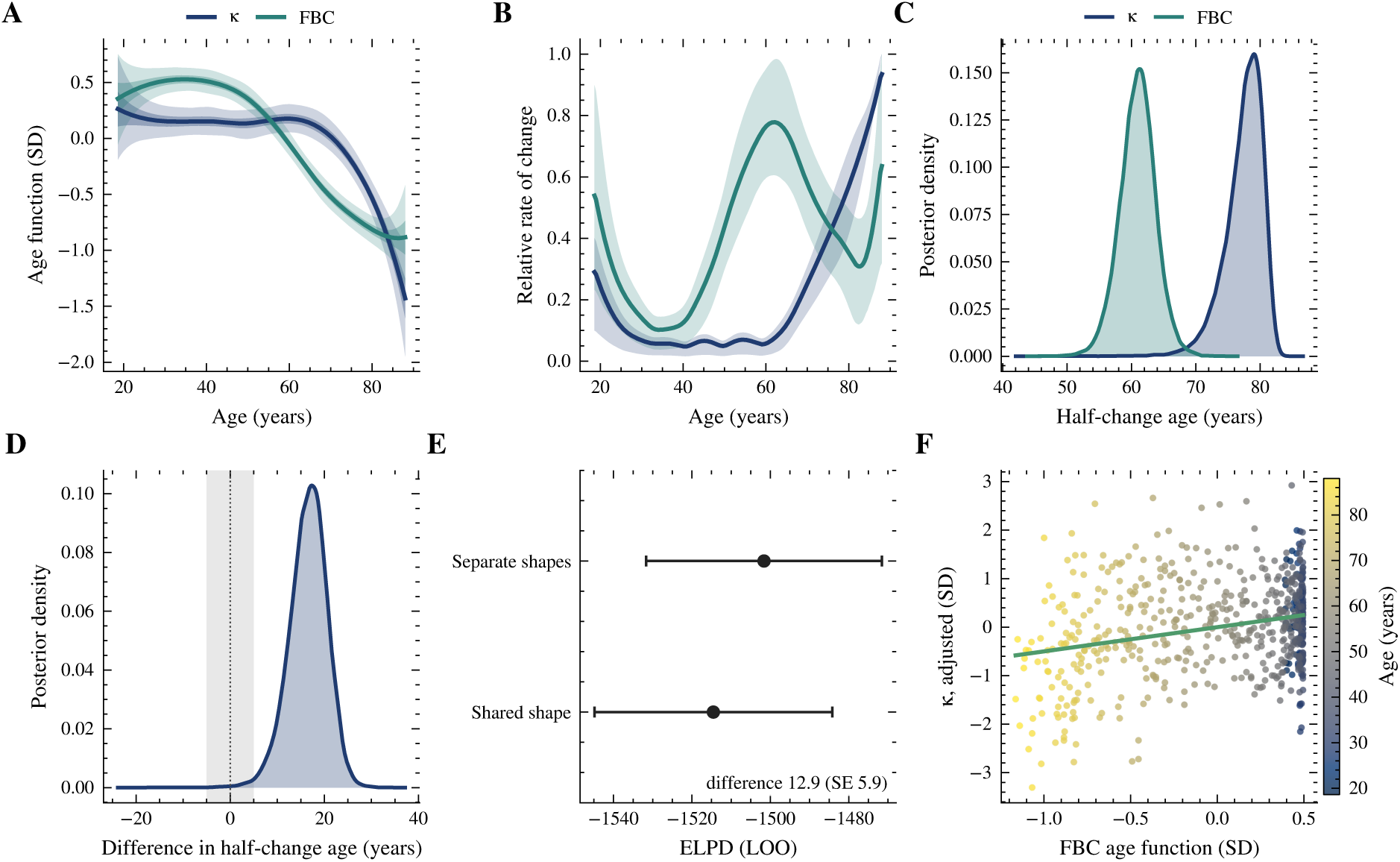
Trajectory of curvature relative to magnitude. (A) Age functions of mean curvature and of fibre bundle capacity (FBC, independent half-tractogram), each in standard deviations, from the model with separate shapes. (B) Absolute rate of change of each function normalised to its maximum (line: posterior mean; band: interquartile range). (C) Posterior of the age at which half of the total change has accumulated and (D) of the difference between the two (grey band: *±*5 years). (E) Expected log predictive density of the shared-shape model, in which curvature is an affine copy of the FBC trajectory, and of the separate-shape model (bars: standard errors). (F) Curvature adjusted for sex and scanner against the FBC age function of the shared-shape model, coloured by age; the line is the fitted gain.

### 3.5 Spatial distribution

Nodal curvature correlated with age at a false discovery rate below 5% in 84 of 200 parcels, negatively in 64 and positively in 20 (Fig. 5; Supplementary Table C2). The strongest negative correlations were in the right and left visual cortex (Spearman *ρ* = −0.46 and −0.39), the left prefrontal cortex (−0.39) and the right frontal operculum and insula (−0.34). No parcel of the ventral attention network showed a positive correlation.

**Figure 5:**
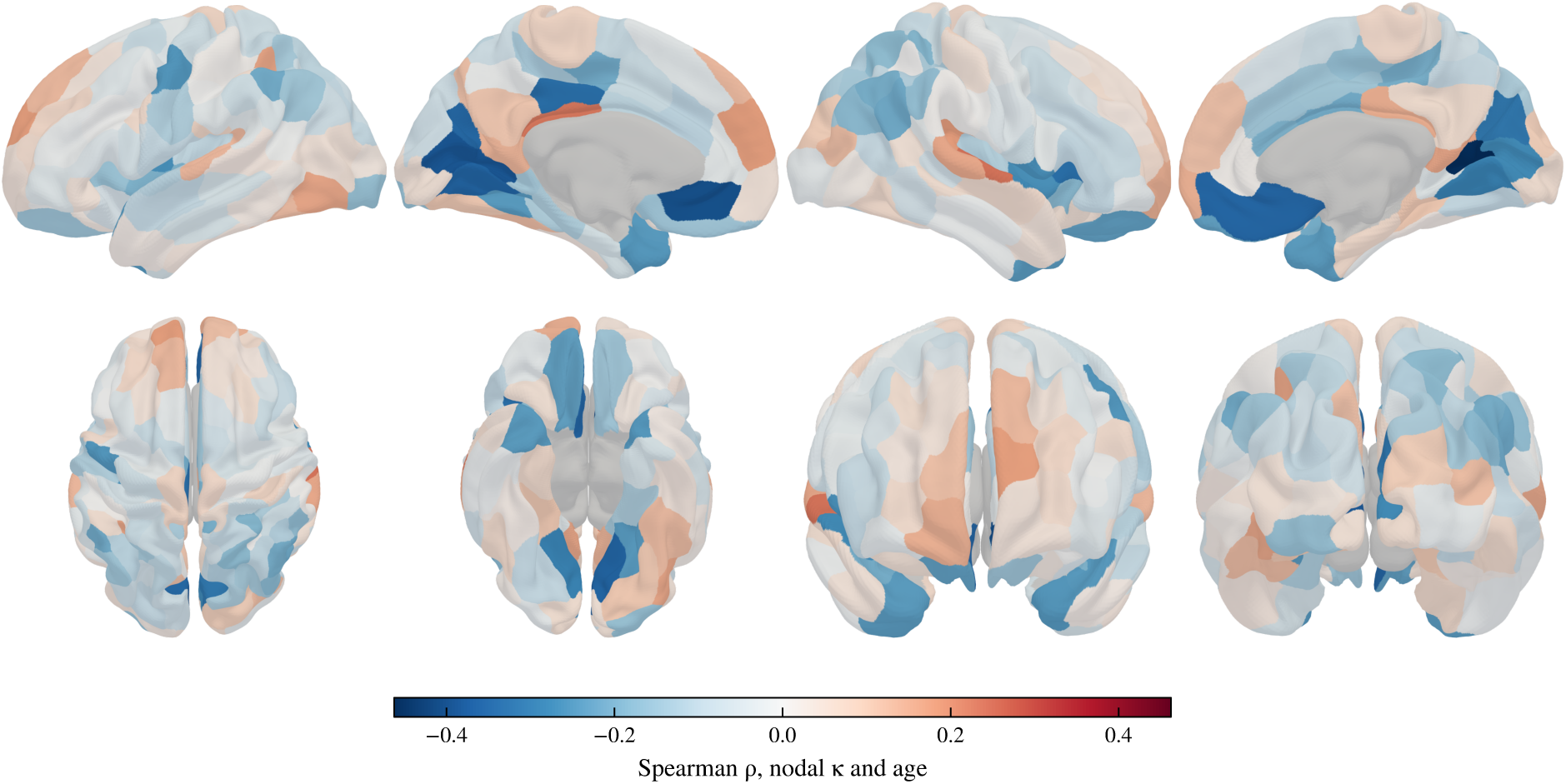
Cortical topography of the age effect. Spearman correlation between age and nodal curvature (mean over the incident pairs of the evaluation set); blue, curvature decreases with age; red, increases. Views, left to right and top to bottom: left lateral, left medial, right lateral, right medial, superior, inferior, anterior and posterior. Grey: medial wall.

At the network level, 12 of the 28 blocks reached *q <* 0.05, all with negative correlations (Fig. 6). All seven blocks involving the ventral attention network were among them: with the limbic network (*ρ* = −0.31), within the ventral attention network (−0.27) and with the visual (−0.27), somatomotor (−0.25), dorsal attention (−0.25), default mode (−0.22) and frontoparietal (−0.21) networks. The other five were visual–visual (−0.30), somatomotor–limbic (−0.29), limbic–limbic (−0.19), visual–limbic (−0.14) and somatomotor–default mode (−0.10). Within the default mode, frontoparietal, dorsal attention and somatomotor networks, *|ρ| ≤* 0.05 (Supplementary Table C3).

**Figure 6:**
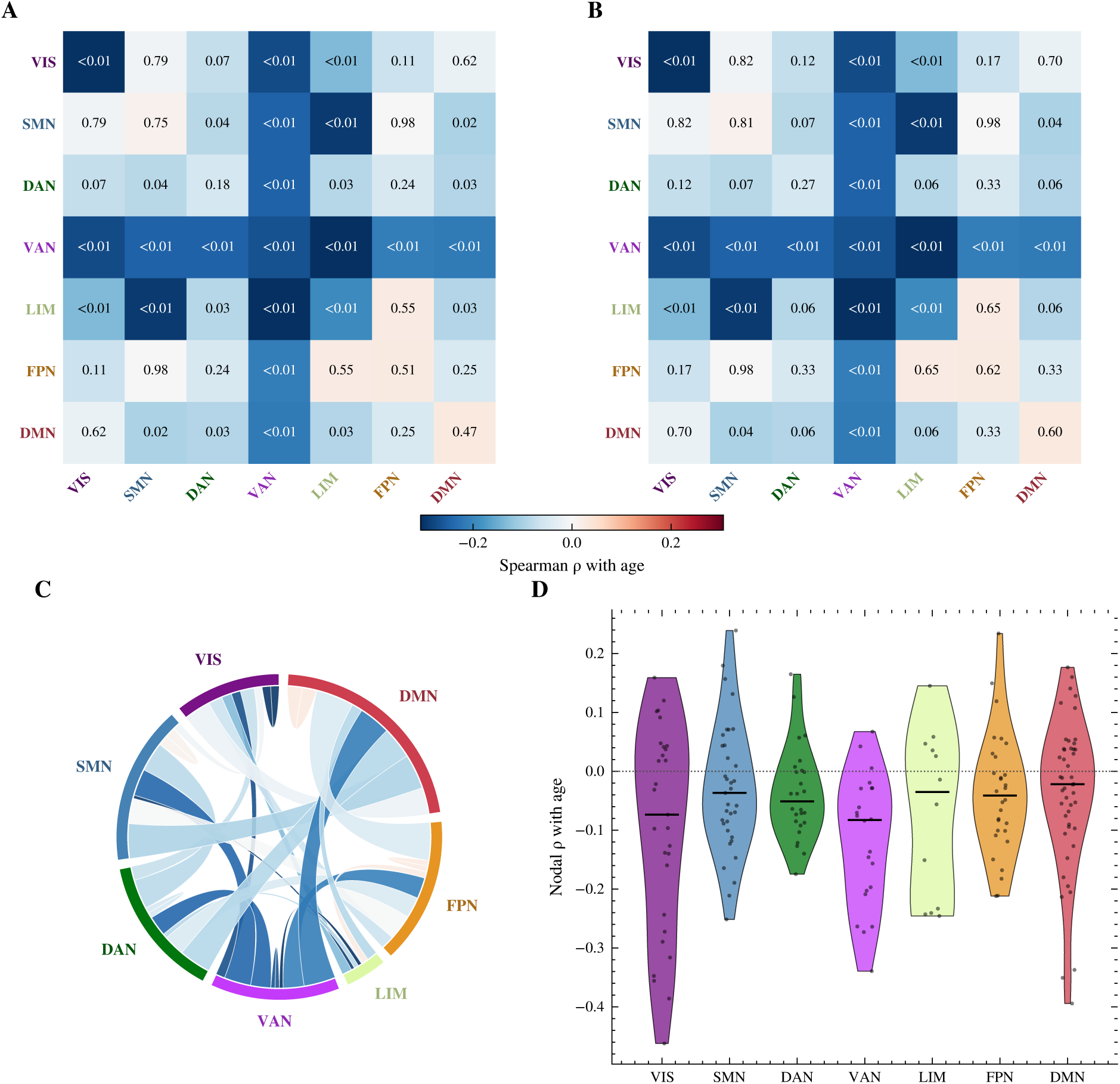
Network organisation of the age effect. (A, B) Spearman correlation between age and mean curvature within (diagonal) and between (off-diagonal) canonical networks over the pairs of the evaluation set; cells show the uncorrected *p* value (A) and the Benjamini–Hochberg *q* value over the 28 blocks (B). (C) Chord diagram of the same blocks: ribbon width is the number of pairs linking two networks, ribbon colour the correlation, on the colour scale of (A). (D) Correlation between age and nodal curvature by network. VIS visual, SMN somatomotor, DAN dorsal attention, VAN ventral attention, LIM limbic, FPN frontoparietal, DMN default mode.

### 3.6 Post hoc test: pairs directly connected in every participant

Of the 10,704 pairs, 2,378 were direct edges in at least 99% of participants. Mean curvature over these pairs did not decrease with age: the change between 25 and 80 years was +0.22 SD (−0.03 to 0.46; probability of direction 0.96; 17% within the ROPE; Supplementary Fig. B5A, D).

### 3.7 Model checks

All models reached R̂ *≤* 1.001 with a bulk effective sample size of at least 6,462 (four chains of 6,000 retained draws). No divergent transitions occurred except in the model of the core pairs (50, 0.2% of draws). Posterior predictive distributions reproduced the observed distribution of curvature overall and in the two younger age tertiles; in the oldest tertile (65 to 88 years) the observed distribution was wider than the replicated distributions. One participant had a Pareto *k* above 0.7, in the trajectory-shape models only (Supplementary Fig. B6).

## 4 Discussion

Across 607 adults, the Ollivier–Ricci curvature of the structural connectome changed little through early and middle adulthood and fell steeply after about 60 years. The expected age-related change in curvature was therefore present, and most of it was not a rescaled image of the decline in connection magnitude: curvature followed its own trajectory, reached the midpoint of its change some 16 years after fibre bundle capacity, and retained a small direct component once capacity, white-matter volume and fibre length were held fixed. The largest share of the change travelled through the shortening of the tractogram’s reach, and it arose in pairs of regions that lost their direct connection, whereas pairs connected in nearly every participant kept their curvature. Taken together, the results describe an ageing connectome that first loses magnitude and, later, loses part of the local redundancy of its wiring (Fig. 7).

**Figure 7:**
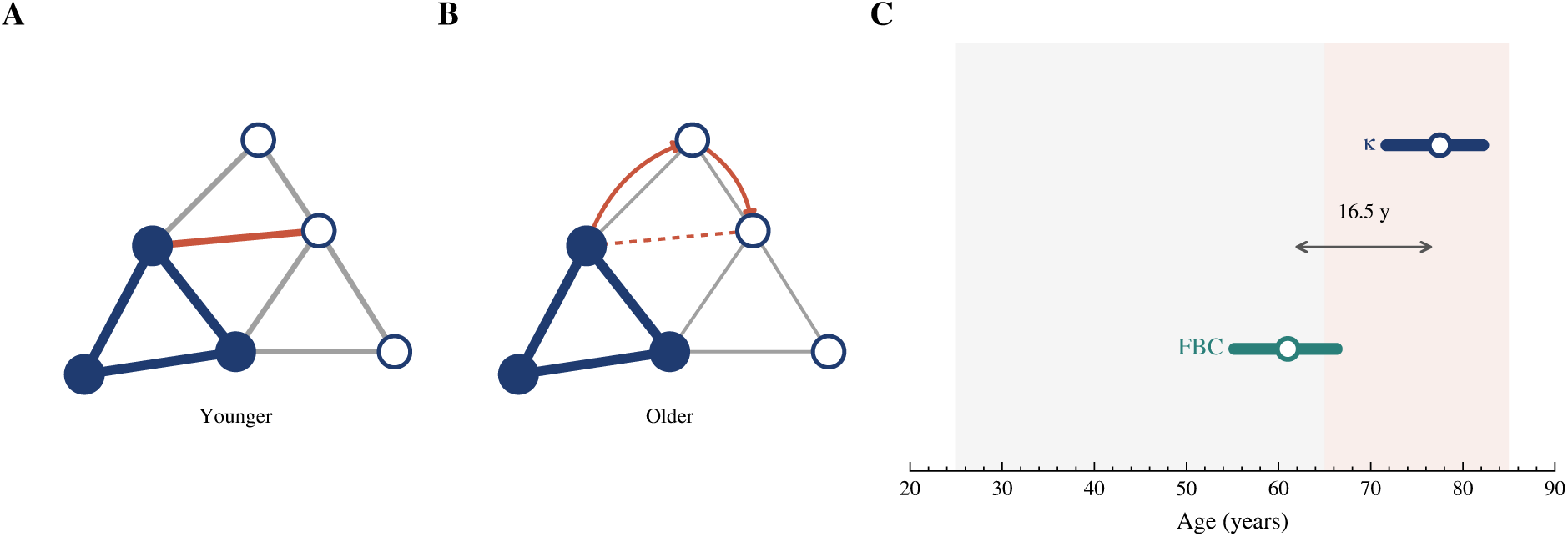
Schematic summary. (A, B) In younger adults (A) the pair highlighted in orange is directly connected and its neighbourhoods overlap; in older adults (B) the direct connection is lost and the relation is carried by a geodesic path through an intermediate region, which lowers its curvature. Pairs connected in nearly every participant (navy triangle) keep their curvature, and peripheral connections (grey) thin. (C) Ages at which half of the total age-related change had accumulated for fibre bundle capacity (FBC) and for curvature (posterior means and 95% highest density intervals). Grey band: ages over which the total change in curvature was within the region of practical equivalence; orange band: the window in which curvature declined, through loss of reach and a direct component.

Positive Ollivier–Ricci curvature marks pairs whose neighbourhoods overlap, so that a random walker leaving either region reaches the other at little transport cost; negative curvature marks bridges between otherwise separate neighbourhoods [13, 14]. Read in these terms, the age effect is a loss of overlap. Because the measure is unchanged by a global rescaling of the weights, the decline could not arise from a uniform thinning of connections; it had to involve which pairs remain directly connected and how weight is distributed among them. The contrast between core and remaining pairs points mainly to the first: curvature fell where direct connections disappeared and was stable where they persisted. This agrees with lifespan studies reporting lower overall cortical connectivity and fewer recovered structural connections in older adults [7, 8], with the preservation of a rich-club core alongside declining hub integration [9], and with late-life modules that are distinguished by strong rather than dense internal connections [10]. In older adults, functional coupling also relies more on indirect structural paths [8], which is what one would expect if relations that were once direct come to be carried by intermediate regions.

Mean fibre length carried most of the age effect. Fibre bundle capacity and white-matter volume also declined with age, but at a given reach both were inversely related to curvature, so that their decline pushed curvature upward and partly offset the loss. We are cautious about reading these opposing paths biologically. One possibility is that, as capacity is lost, the remaining weight concentrates on shorter, locally embedded connections whose neighbourhoods overlap more; another is that the three variables share variance that the model apportions imperfectly. The direct effect was small overall but became substantial after 65 years, when it matched the path through fibre length in size. When streamline-weighted fractional anisotropy replaced fibre bundle capacity (Supplementary Section B2), the direct effect was no longer distinguishable from zero, suggesting that this late component follows the microstructural state of the remaining fibres more than their quantity. Such a reading fits the acceleration of white-matter microstructural change in later life [3, 4] and the increasingly shared pattern of microstructural ageing across tracts [6]. It is also compatible with a less biological account: atrophy and enlarged cerebrospinal spaces change where streamlines terminate, and both fibre length and anisotropy are sensitive to these factors [37].

The trajectory of curvature did not mirror that of magnitude. Fibre bundle capacity reached the midpoint of its age-related change at about 61 years, in keeping with white-matter volume and anisotropy that peak in young adulthood and decline from midlife [1, 2], whereas curvature reached its midpoint at about 77 years. One interpretation is that the redundancy captured by curvature buffers the earlier loss of magnitude, in line with proposals that relate curvature to network robustness [14, 15]. A more modest interpretation fits the data equally well: if curvature responds mainly once direct connections are lost, an apparent lag would follow without any additional reserve mechanism. The cross-sectional design cannot separate these accounts or establish temporal order within individuals.

The decline was also spatially selective. Every network block involving the ventral attention network lost curvature, as did visual and limbic relations, while curvature within the default mode, frontoparietal, dorsal attention and somatomotor networks was essentially unchanged. The salience system is anchored in fronto-insular and anterior cingulate cortex with strong connections to limbic structures [38], and functional studies have related its connectivity with visual and default-mode regions to age and cognitive performance [39] and reported weaker coupling with the locus coeruleus in older adults [40]. Not all functional work agrees: one study found the salience and default-mode networks comparatively spared relative to executive and dorsal attention networks [41], and most evidence on salience-network ageing is functional rather than structural. Our results may offer a structural counterpart rather than a replication, and they should be weighed against the anatomy of the insula and frontal operculum, regions bordered by large sulci where atrophy may affect tractography more than elsewhere.

Two complementary observations bear on the same picture. Observed curvature was consistently lower than in null graphs that preserved each participant’s topology and node strengths [36] (Supplementary Section B4), and the gap narrowed with age in two phases, in early adulthood and after 65 years. A drift of the weight arrangement toward this null would parallel the decreasing segregation of functional systems with age [42, 43], although rising measurement noise in older tractograms could produce the same pattern. Men also had lower curvature than women. Greater overall cortical connectivity has been reported in women [7], but sex differences in connectome organisation are closely tied to brain size [44], which was not modelled here, so we do not interpret this difference further.

These results rest on design choices that differ from much of the connectome literature. Thresholding alters network measures and can turn differences in overall connectivity into apparent differences in topology [11, 12], whereas dense weighted structural connectomes do not require the removal of weak connections [45]. We therefore computed curvature on dense graphs, read it on a common distance-dependent consensus set of pairs [20], and estimated magnitude and curvature from disjoint halves of each tractogram. These choices may also help explain why the direction of our effect differs from that reported for functional networks, in which curvature was higher in older adults across proportionally thresholded densities [17]: correlation-based graphs may gain triangles as functional systems dedifferentiate [42], whereas structural graphs lose direct connections.

The study has limitations. The design is cross-sectional, so the trajectories and the decomposition into direct and indirect effects describe differences between people, not change within them, and cohort effects cannot be excluded. Cam-CAN is population-derived but healthy [21, 22], and the tracking quality control removed 29 participants aged 68 years or older, probably those with the most atrophic brains; the late decline and the wider spread of curvature in the oldest tertile are therefore more likely to be underestimated than overestimated. Tractography remains prone to false positive and false negative connections [37], and reading pairs without a direct connection through geodesic paths makes part of the decline a consequence of how curvature is defined once a connection is absent. All results were obtained with one parcellation at one resolution, at a single site with two scanners.

Several predictions follow from these results and can be tested. In longitudinal data, the loss of a direct connection should precede the decline of curvature in the same pair, and pairs that keep their connection should remain stable. After 65 years, measures more specific to myelin and axonal density should account for the direct effect that fibre bundle capacity leaves unexplained. If curvature indexes the local redundancy of salience-network relations, its decline should relate to attention and cognitive control beyond magnitude and atrophy, and should be more pronounced in people on a path toward cognitive impairment. Until such tests are made, the results are perhaps best read as a description of when and where the local geometry of the ageing connectome changes, and of how much of that change goes beyond the loss of connection magnitude.

## Acknowledgements

Data collection and sharing for this project was provided by the Cambridge Centre for Ageing and Neuroscience (CamCAN). CamCAN funding was provided by the UK Biotechnology and Biological Sciences Research Council (grant number BB/H008217/1), together with support from the UK Medical Research Council and University of Cambridge, UK. R.D. thanks the Conselho Nacional de Desenvolvimento Científico e Tecnológico (CNPq) and the Coordenação de Aperfeiçoamento de Pessoal de Nível Superior (CAPES). R.W. thanks CNPq, CAPES and the Fundação de Amparo à Pesquisa e Inovação do Estado de Santa Catarina (FAPESC) for their support. Both authors thank the Cam-CAN participants for the time they dedicated to science.

## CRediT authorship contribution statement

**Rodrigo Debona:** Conceptualization, Methodology, Software, Validation, Formal analysis, Investigation, Resources, Data curation, Writing – original draft, Writing – review & editing, Visualization, Project administration. **Roger Walz:** Conceptualization, Supervision, Writing – review & editing.

## Declaration of generative AI use

A large language model (Claude.ai, Anthropic Inc.) was used for methodological review, review of the Python code, and revision and translation of the manuscript, as the authors are not native speakers of English. All data and references were reviewed by the authors, who take full responsibility for the accuracy of the data presented here.

## Data availability

Cam-CAN data are available from the Cam-CAN data repository (https://camcan-archive.mrc-cbu.cam.ac.uk/dataaccess/) under its data use agreement, which reserves the distribution of the data to the Cam-CAN team. For that reason we do not redistribute participant-level data or the connectomes derived from them. Annex A of the Supplementary Material documents the processing chain from the released diffusion data to the quantities analysed here.

## Code availability

The analysis code (Python) is available at Zenodo (https://doi.org/10.5281/zenodo.24783128).

