## Supplementary Material for "The geometry of the human structural connectome ages later than its magnitude"

Annex A gives extended methods, Annex B the complementary analyses with their results and discussion, and Annex C supplementary figures and tables. Figures and tables are numbered within each annex.

**Section A2 – Tracking quality control** **6**

**Section A3 – Split-half tractograms** **6**

**Section A4 – Model specification** **6**

**Section A5 – Strength-preserving null graphs** **7**

**Section A6 – Evaluation pair set** **7**

**Section A7 – Curvature computation** **7**

**Annex B. Complementary analyses: results and discussion** **9**

**Section B1 – Reliability of the split-half measures and scale invariance** **9**

**Section B2 – Fractional anisotropy as the magnitude variable** **11**

**Section B3 – Age effect by pair distance** **11**

**Section B4 – Weight arrangement relative to a strength-preserving null (post hoc)** **12**

**Section B5 – Model adequacy** **13**

**Annex C. Supplementary figures and tables** **15**

**Section C1 – Supplementary figures** **15**

- Subsection C1A – Cohort and tractogram descriptors . . . 15
- Subsection C1B – The evaluation pair set . . . 16
- Subsection C1C – The curvature landscape . . . 17
- Subsection C1D – Pairs with the strongest age effect . . . 18

**Section C2 – Supplementary tables** **19**

- Subsection C2A – Pair set and spatial distribution . . . 19
- Subsection C2B – Trajectory shape and model diagnostics . . . 22

**References** **24**

### Annex A. Extended methods

#### A1 Image acquisition and diffusion processing

##### A1A Acquisition

Imaging data were acquired by the Cam-CAN project at the MRC Cognition and Brain Sciences Unit, Cambridge, on Siemens 3T TIM Trio systems with a 32-channel head coil [1]. The scanner unit (two Trio systems of the same site, recorded in the Cam-CAN participant table) was modelled as a covariate. The sequences used here are summarised in Table A1.

**Table A1:** Acquisition parameters of the sequences used in this study, as reported by Taylor et al. [1].

| | Diffusion-weighted imaging | T1-weighted imaging |
| --- | --- | --- |
| Sequence | Twice-refocused spin-echo EPI | 3D MPRAGE |
| Repetition / echo time | 9100 / 104 ms | 2250 / 2.99 ms |
| Inversion time, flip angle | – | 900 ms, $9^\circ$ |
| Voxel size | 2 mm isotropic | 1 mm isotropic |
| Coverage | 66 axial slices, FOV $192 \times 192$ mm | FOV $256 \times 240 \times 192$ mm |
| Diffusion encoding | b = 1000 and 2000 $\mathrm{s/mm^2}$, 30 directions each; three b = 0 volumes | – |
| Acceleration | GRAPPA 2 | GRAPPA 2 |

##### A1B Software and computing environment

All processing ran on a single workstation (Table A2). Graphics processing was used for eddy-current correction, Synb0-DisCo, HD-BET and the Bayesian models.

**Table A2:** Software and computing environment.

| Component | Version |
| --- | --- |
| MRtrix3 | 3.0.8 |
| FSL (eddy_cuda, topup, applytopup, FLIRT; FIRST and FAST through 5ttgen) | 6.0.7.22 |
| ANTs (N4BiasFieldCorrection) | 2.6.5 |
| HD-BET | 2.0.1 |
| Synb0-DisCo (container) | 3.1 |
| FreeSurfer | 8.2.0 |
| Python libraries | NumPy 2.4.4, nibabel 5.4.2; NumPyro, JAX and POT as in the code repository |
| Operating system | Ubuntu 24.04.4 LTS |
| Hardware | AMD Ryzen 9 5950X, 128 GB RAM, NVIDIA RTX 3090 (24 GB) |

##### A1C Diffusion preprocessing

Steps were applied in the following order. (1) The diffusion series was converted to MRtrix format with its gradient table embedded. (2) Thermal noise was removed by Marchenko–Pastur principal component analysis (`dwidenoise`; default $5 \times 5 \times 5$ sliding window) [2]. (3) Gibbs ringing was removed by local sub-voxel shifts (`mrdegibbs`; 20 shifts) [3]. (4) Head motion and eddy-current distortions were corrected with `eddy_cuda` through `dwifslpreproc` without a reverse phase-encoded acquisition (linear second-level model, outlier replacement, shelled data) [4]. (5) Susceptibility distortion was then corrected with a synthetic undistorted $b = 0$ image generated from the participant's T1-weighted image by Synb0-DisCo [5, 6]; the field was estimated by `topup` from the pair formed by the distorted mean $b = 0$ image and the synthetic image [7], and applied to the eddy-corrected series with `applytopup` (Jacobian modulation). Because the twice-refocused spin-echo sequence reduces eddy currents at acquisition, the eddy step mainly corrects motion, and the susceptibility field, being static across volumes, can be applied once after it at the cost of a single interpolation. Inside the Synb0-DisCo container, the T1-weighted intensity normalisation used N4 bias correction in place of the unavailable `nu_correct`. (6) Residual intensity bias was corrected with N4 (`dwibiascorrect ants`) [8]. (7) A brain mask was obtained by skull-stripping the T1-weighted image with HD-BET [9] and bringing the mask to diffusion space.

#### A1D Anatomical processing and registration

Each T1-weighted image was processed with FreeSurfer 8.2.0 (`recon-all`) [10], and the Schaefer 200-parcel, seven-network atlas [11, 12] was projected onto each participant's cortical surface and written as a volume in native space; subcortical labels were not used as nodes. The HD-BET-stripped T1-weighted image was registered to the mean $b = 0$ image with a rigid (six degrees of freedom) FLIRT registration using normalised mutual information as cost [13]; the transform was converted to MRtrix world coordinates (`transformconvert flirt_import`) and used for every image moved from T1-weighted to diffusion space, so that the tissue segmentation and the parcellation share one registration.

#### A1E Fibre orientation distributions

Response functions for white matter, grey matter and cerebrospinal fluid were estimated without a T1-weighted image (`dwi2response dhollander`) [14]. Fibre orientation distributions were estimated by multi-shell multi-tissue constrained spherical deconvolution (`dwi2fod msmt_csd`; maximal harmonic order 8 for white matter) [15] and jointly normalised for intensity across tissues (`mtnormalise`). A diffusion tensor was fitted to the preprocessed series (`dwi2tensor`) to obtain fractional anisotropy.

#### A1F Tractography and filtering

A five-tissue-type image was generated from the stripped T1-weighted image (`5ttgen fsl -premasked`) and moved to diffusion space with the registration above; the grey–white matter interface was extracted (`5tt2gmwmi`) as the seeding region. Five million streamlines were generated with second-order integration over fibre orientation distributions (`tckgen`, iFOD2) [16] under anatomically constrained tractography [17], with backtracking, cropping at the grey–white matter interface, a FOD amplitude cutoff of 0.06, step size 0.625 mm, maximum angle $45^\circ$ per step and streamline lengths between 5 and 250 mm. Streamline weights were then estimated with SIFT2 (`tcksift2`) using the same tissue image, and the proportionality coefficient $\mu$ was stored [18].

#### A1G Parcellation and streamline assignment

The native-space parcellation was brought to diffusion space with the same rigid transform and nearest-neighbour interpolation (`mrtransform`). Streamlines were assigned to the parcels containing their endpoints with a radial search of up to 4 mm (`tck2connectome`; symmetric, zero diagonal), and the per-streamline assignments were stored, so that every connectome in this study could be rebuilt by summing streamline weights over the stored assignments. All 200 parcels were present in every retained participant.

##### A1H Streamline-level measures

Streamline lengths were obtained with `tckstats -dump`, and the mean fractional anisotropy along each streamline with `tcksample -stat_tck mean`. For every edge, the mean streamline length was recorded from the full tractogram; the participant's fibre length was the average of these edge lengths weighted by the half-A SIFT2 edge weights, and the participant's mean fractional anisotropy was the SIFT2-weighted mean of the streamline values in half A.

#### A2 Tracking quality control

For each participant, the fraction of the five million streamlines whose two endpoints were assigned to two different cortical parcels was computed. Its expected value for each age was estimated with a cubic B-spline regression (six basis functions) on the whole cohort, and the residuals were converted to robust $z$ scores using the median and the scaled median absolute deviation ($1.4826 \times \mathrm{MAD}$). Participants with $z < -3$ were excluded, a criterion that targets failed tracking relative to the age norm rather than low values due to age itself.

#### A3 Split-half tractograms

Streamline order was preserved throughout, so that the half membership of each streamline could be mapped back to the original assignment. For each half, the selected streamlines were extracted with `tckedit` (single thread, order preserving) and `tcksift2` was run with the participant's normalised white-matter fibre orientation distribution and five-tissue-type image, as in the original fit. Within an edge with $n$ streamlines, alternation gave each half $\lfloor n/2 \rfloor$ or $\lceil n/2 \rceil$ streamlines, the odd one assigned at random; the random generator was seeded per participant. Half connectomes were built by summing the refitted weights over edges, and a rebuild from the full tractogram reproduced the stored count and SIFT2 matrices exactly. Edges with fewer than two streamlines in the full tractogram were set to zero in both halves. Agreement between halves is reported in Annex B, section B1.

#### A4 Model specification

All models shared the following components. The age function was $f(\mathrm{age}) = \mathbf{B}(\mathrm{age})\,\mathbf{c} - \overline{\mathbf{Bc}}$, with $\mathbf{B}$ a cubic B-spline basis of ten functions over the observed age range and coefficients built from a second-order random walk: $c_1 = 0$, first differences $\Delta c_k$ with $\Delta c_1 \sim \mathcal{N}(0, 1)$ and $\Delta c_{k+1} = \Delta c_k + \tau z_k$, $z_k \sim \mathcal{N}(0, 1)$, $\tau \sim \text{Half-Normal}(1)$. Centring over the data kept the intercept identified. The likelihood was Student-$t$ with scale $\sigma \sim \text{Half-Normal}(1)$ and degrees of freedom $\nu \sim \text{Gamma}(2, 0.1)$. Sex was coded $\pm 0.5$ and scanner as an indicator. Priors are listed in Table A3; on standardised outcomes they allow age changes of several standard deviations while excluding implausible magnitudes. In the path model, each of the three age-dependent variables had its own intercept, covariate coefficients, age function and likelihood, and entered the curvature equation through its observed standardised value. Posterior age functions were evaluated on a grid of 200 ages; contrasts and half-change ages were computed per draw. Sampling started from the prior median.

**Table A3:** Prior distributions of the Bayesian models. Outcomes and continuous predictors were standardised, so prior scales are in standard deviations.

| Parameter | Prior | Rationale |
| --- | --- | --- |
| Intercepts | $\mathcal{N}(0, 1)$ | Outcomes standardised |
| Sex and scanner coefficients | $\mathcal{N}(0, 0.5)$ | Covariate effects rarely exceed 1 SD |
| Path slopes $\delta_j$ | $\mathcal{N}(0, 0.5)$ | Weakly informative, SD per SD |
| Spline initial slope | $\mathcal{N}(0, 1)$ | Allows changes of several SD across the lifespan |
| Spline second differences | $\mathcal{N}(0, \tau)$, $\tau \sim \text{Half-}\mathcal{N}(1)$ | Second-order random walk penalises wiggliness |
| Residual scale $\sigma$ | $\text{Half-}\mathcal{N}(1)$ | Outcomes standardised |
| Degrees of freedom $\nu$ | $\text{Gamma}(2, 0.1)$ | Weakly informative [19] |
| Shared-shape gain | $\mathcal{N}(0, 1)$ | Allows either sign |

#### A5 Strength-preserving null graphs

For each participant, the half-B weights were randomly permuted over the existing edges, so that the binary topology was unchanged, and the permutation was refined by simulated annealing (30 proposed swaps per edge, decreasing temperature) to minimise the squared difference between the null and observed node strengths [20]. Ten null graphs were generated per participant with participant-specific seeds. Mean curvature over the evaluation set was computed on each null graph exactly as on the observed graph, and the excess of observed over null curvature was the observed mean minus the mean over the ten nulls.

#### A6 Evaluation pair set

The pair set was built from the binary half-A connectomes. Following Betzel et al. [21], intra- and inter-hemispheric pairs were treated separately. For each class, the target number of pairs was the mean number of edges of that class across participants, and the empirical distribution of the Euclidean distances of all participants’ edges was divided into that number of bins of equal probability. Within each bin, the pair with the highest prevalence was retained, with ties broken by the mean weight after normalising each connectome to unit total weight. Prevalence was the proportion of participants in whom a pair was an edge, computed within each age decile and averaged across deciles, so that every decade contributed equally to the vote. The age-balanced set coincided almost exactly with the set obtained from unweighted prevalence (Jaccard index 0.999; Table C1).

#### A7 Curvature computation

Curvature was computed on the half-B connectome of each participant for all 19,900 parcel pairs and then read on the evaluation set. Edge lengths were the reciprocals of the SIFT2 edge weights, and geodesic distances were obtained with Dijkstra’s algorithm on the undirected graph. For each pair, the cost matrix of the optimal transport problem was the matrix of geodesic distances between the supports of the two lazy random-walk measures, and the Wasserstein-1 distance was obtained exactly with the network simplex solver of POT (`ot.emd2`) [22]. Curvature was left undefined for pairs in different connected components or involving a node of zero strength. Nodal curvature was the mean over the pairs of the evaluation set incident to a parcel, and network curvature the mean over the pairs of the evaluation set linking two canonical networks.

### Annex B. Complementary analyses: results and discussion

#### B1 Reliability of the split-half measures and scale invariance

**Results.** Splitting each tractogram edge by edge and refitting SIFT2 on each half produced two nearly identical connectomes. Edge weights of the two halves agreed closely within participants, and the relative imbalance between halves was centred on zero and decreased as the number of streamlines per edge grew (Fig. B1A, B). Across participants, the two halves agreed almost perfectly in fibre bundle capacity, in the SIFT2 proportionality coefficient, in mean fractional anisotropy and in mean curvature (Table B1; Fig. B1C–F). Multiplying every weight of a connectome by a constant left curvature unchanged up to numerical precision (largest absolute difference $1.8 \times 10^{-15}$; Fig. B2).

**Discussion.** At five million streamlines, the sampling noise of the tractogram is small relative to differences between people, so drawing magnitude and curvature from disjoint halves removes a shared source of error at almost no cost in precision. The same reliability makes a measurement-error correction of fibre bundle capacity unnecessary. The scale invariance confirms that curvature in this study responds to how weight is distributed over the graph and not to its total amount. One participant showed atypically high values of fibre bundle capacity, of the proportionality coefficient and of mean anisotropy in both halves (Fig. B1C, D, F); the Student-$t$ likelihood limits the influence of such observations.

**Table B1:** Agreement between the two disjoint half-tractograms, each with its own SIFT2 fit (Pearson correlation across participants).

| Measure | r (half A, half B) |
| --- | ---: |
| Mean $\kappa$ over the pair set | 0.99962 |
| log FBC | 0.99999 |
| SIFT2 proportionality coefficient $\mu$ | 0.99998 |
| Streamline-weighted mean FA | 0.99999 |

Measurement error in fibre bundle capacity was negligible (split-half $r = 0.99999$).

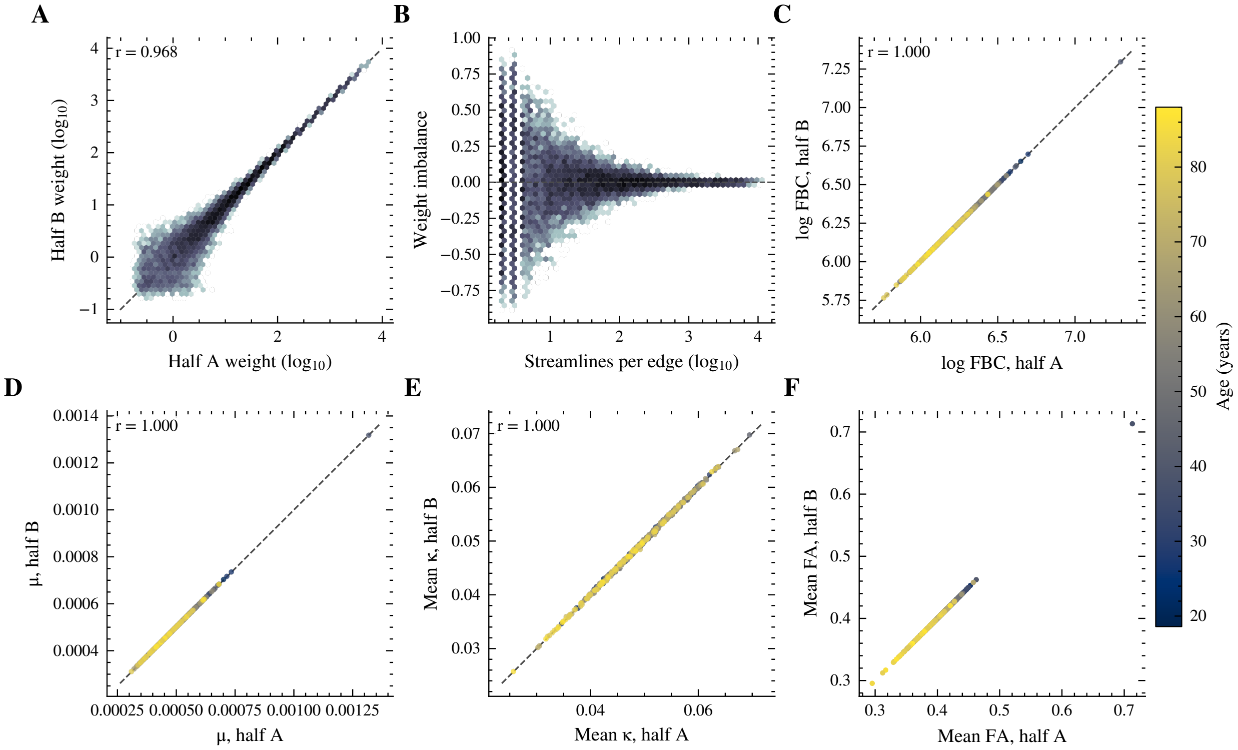

**Figure B1:** Split-half design. Every tractogram was divided into two disjoint halves by alternating, in random order, the streamlines of each edge, and SIFT2 was refitted on each half. (A) Edge weights of the two halves in a participant of median age. (B) Relative weight imbalance between halves against the number of streamlines of the edge. (C) Fibre bundle capacity (FBC), (D) SIFT2 proportionality coefficient, (E) mean curvature over the pair set and (F) streamline-weighted mean fractional anisotropy (FA), half A against half B, coloured by age. Dashed lines are identities.

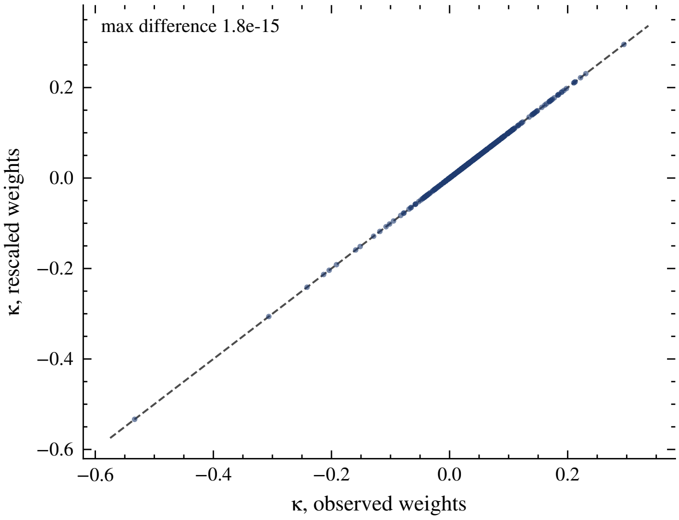

**Figure B2:** Scale invariance of the curvature. Ollivier–Ricci curvature of 400 random pairs in the connectome of a participant of median age against the curvature of the same graph with every weight multiplied by 7.3. Because transition probabilities are normalised and distances are reciprocal weights, curvature depends only on the relative distribution of weights. Dashed line, identity.

#### B2 Fractional anisotropy as the magnitude variable

**Results.** Streamline-weighted mean fractional anisotropy declined with age and was positively related to fibre bundle capacity (Fig. B3A, B). When it replaced fibre bundle capacity in the path model, with white-matter volume and fibre length retained, the direct effect of age on curvature was $+0.11$ SD (95% HDI $-0.12$ to 0.33; 44% within the ROPE), the indirect effect through anisotropy was $-0.35$ SD ($-0.51$ to $-0.19$), through fibre length $-0.86$ SD ($-1.06$ to $-0.65$) and through white-matter volume $+0.33$ SD (0.22 to 0.45); the implied total change was $-0.76$ SD ($-1.04$ to $-0.49$) (Fig. B3C; Table B2).

**Discussion.** The path through fibre length was nearly the same whichever magnitude variable was used, so the dominance of reach does not depend on how magnitude is measured. The small direct effect left by fibre bundle capacity was absorbed by anisotropy, which indicates that the component of the age effect not explained by capacity, atrophy and reach travels with the microstructural state of the streamlines. Anisotropy mixes myelin, axonal density and fibre geometry, and it also influences where tractography proceeds, so this analysis cannot say which of these properties is involved.

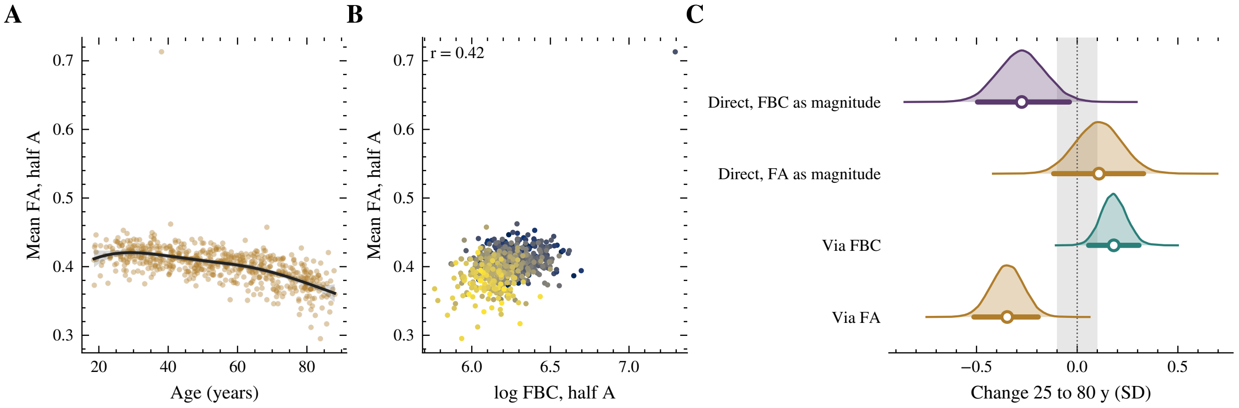

**Figure B3:** Mean fractional anisotropy (FA) as an alternative magnitude. (A) Streamline-weighted mean FA of the half-A tractogram against age and (B) against fibre bundle capacity (FBC). (C) Direct effect of age on mean curvature and indirect effect through the magnitude variable when it is FBC or FA, with white-matter volume and mean fibre length in both models (dots: means; bars: 95% highest density intervals; grey band: region of practical equivalence).

#### B3 Age effect by pair distance

**Results.** When the evaluation set was divided into terciles of Euclidean distance (cut-offs at 53 and 80 mm), mean curvature decreased with age in each tercile: $-0.65$ SD ($-0.89$ to $-0.41$) for short pairs, $-0.53$ SD ($-0.80$ to $-0.26$) for medium pairs and $-0.74$ SD ($-1.00$ to $-0.47$) for long pairs, with similar age functions (Fig. B4; Table B2).

**Discussion.** The decline is not confined to long pairs, which argues against an explanation based only on the loss of long-range streamlines in older brains. Fibre length nonetheless mediated most of the effect in the main analysis; read together, the two results suggest that shortening of reach affects pairs at every distance, for instance through the loss of streamlines that once joined a pair directly, rather than only the longest connections.

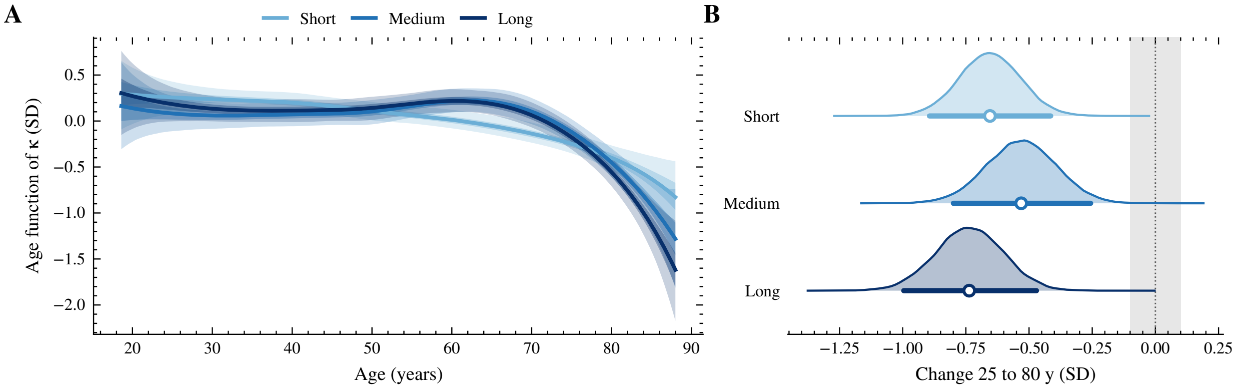

**Figure B4:** Age effect by pair distance. The evaluation set was divided into terciles of Euclidean distance (53 and 80 mm cut-offs). (A) Age functions of mean curvature in each tercile and (B) posteriors of the change from 25 to 80 years.

#### B4 Weight arrangement relative to a strength-preserving null (post hoc)

**Results.** This test was added after the main results were known. Observed mean curvature was lower than the mean curvature of null graphs that kept each participant's binary topology and node strengths in every participant, and the two were positively related across participants (Fig. B5B). The excess of observed over null curvature increased with age by $+1.30$ SD between 25 and 80 years (1.05 to 1.56), in two phases: $+0.46$ SD (0.23 to 0.70) between 25 and 45 years, $+0.09$ SD ($-0.11$ to 0.28; 51% within the ROPE) between 45 and 65 years and $+1.17$ SD (0.86 to 1.48) between 65 and 85 years (Fig. B5C, E; Table B2). Panels A and D of Fig. B5 show the post hoc test on the core pairs reported in the main text.

**Discussion.** The observed arrangement of weights lowers curvature relative to an arrangement with the same strengths, and this difference shrinks with age. One reading is that the specific allocation of weight that characterises younger connectomes is progressively lost, in line with the decreasing segregation of functional systems with age [23, 24]. The two-phase pattern, with a change in early adulthood, a plateau in midlife and a larger change after 65 years, would fit a late maturational adjustment followed by degeneration. An increase of measurement noise in older tractograms, which would also push weights toward exchangeability, could produce a similar pattern, and the present data do not separate the two.

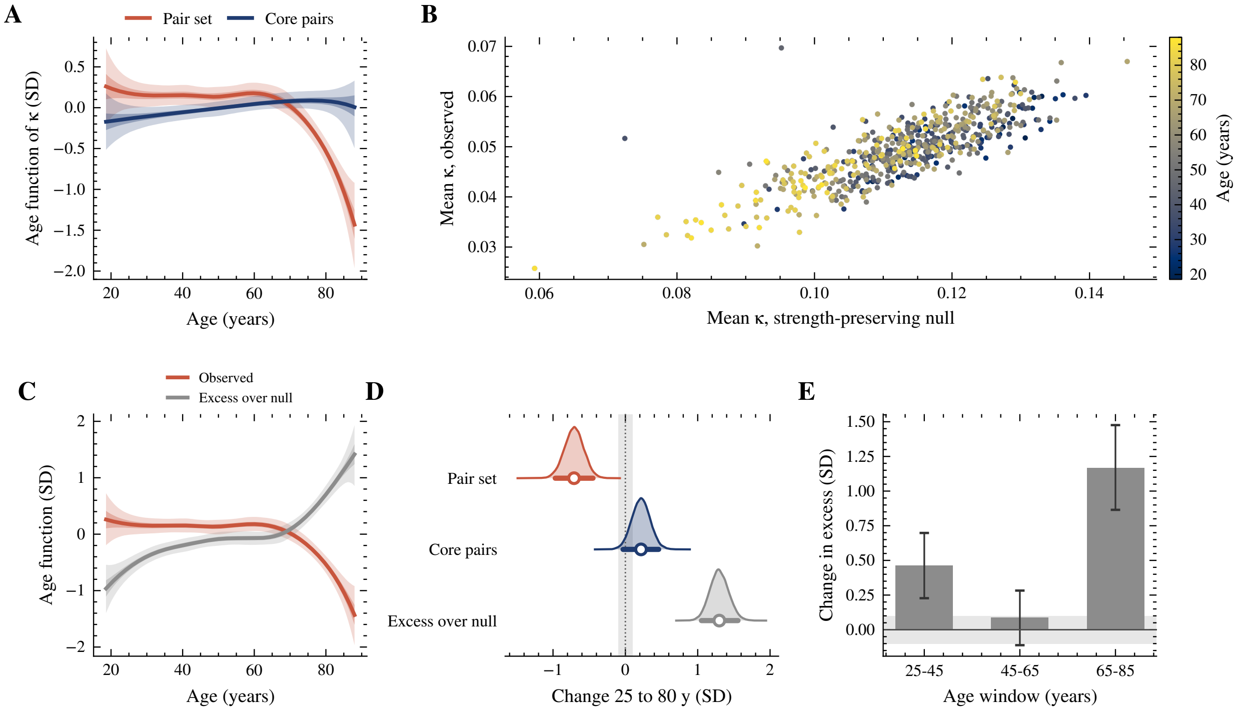

**Figure B5:** Post hoc tests. (A) Age function of mean curvature over the whole pair set and over the 2,378 core pairs that are a direct edge in at least 99% of participants. (B) Observed mean curvature against the mean of ten null graphs per participant that keep the binary topology and the node strengths and redistribute the weights over the existing edges, coloured by age. (C) Age functions of observed curvature and of its excess over the null. (D) Posteriors of the change from 25 to 80 years. (E) Change of the excess over the null within each age window, with 95% highest density intervals; grey band, region of practical equivalence.

**Table B2:** Posterior summaries of the complementary analyses and post hoc tests: change between 25 and 80 years (or within the stated window), in standard deviations of the respective outcome. ROPE, region of practical equivalence ($\pm 0.1$ SD).

| Analysis | Mean [95% HDI] (SD) | P(direction) | % in ROPE |
| --- | ---: | ---: | ---: |
| Total, primary | -0.71 [-0.97, -0.45] | 1.0 | 0.0 |
| Total, short pairs | -0.65 [-0.89, -0.41] | 1.0 | 0.0 |
| Total, medium pairs | -0.53 [-0.80, -0.26] | 1.0 | 0.1 |
| Total, long pairs | -0.74 [-1.00, -0.47] | 1.0 | 0.0 |
| Direct, primary | -0.28 [-0.49, -0.04] | 0.991 | 6.5 |
| Direct, FA as magnitude | 0.11 [-0.12, 0.33] | 0.826 | 44.0 |
| Indirect via FA | -0.35 [-0.51, -0.19] | 1.0 | 0.1 |
| Post hoc, total, core pairs | 0.22 [-0.03, 0.46] | 0.958 | 17.2 |
| Post hoc, excess over null, total | 1.30 [1.05, 1.56] | 1.0 | 0.0 |
| Post hoc, excess over null, 25 to 45 y | 0.46 [0.23, 0.70] | 1.0 | 0.1 |
| Post hoc, excess over null, 45 to 65 y | 0.09 [-0.11, 0.28] | 0.808 | 50.9 |
| Post hoc, excess over null, 65 to 85 y | 1.17 [0.86, 1.48] | 1.0 | 0.0 |

#### B5 Model adequacy

**Results.** Replicated data from the total-effect model reproduced the observed distribution of mean curvature over the whole sample and within the two younger age tertiles. In the oldest tertile (65 to 88 years), the observed distribution was wider and flatter than the replicated distributions (Fig. B6A–D). Leave-one-out estimates were reliable for all participants in the total-effect models, and one participant had a Pareto $k$ above 0.7 in the two trajectory-shape models (Fig. B6E; Table C6). Every model reached $\hat{R} \leq 1.001$ (Fig. B6F; Table C5).

**Discussion.** The model assumes a constant residual spread across ages, whereas curvature varies more between people in the oldest group. The location of the age function, which carries the inferences of this study, is little affected by this misfit, but intervals for the oldest ages may be somewhat too narrow, and a location–scale model that lets the spread change with age would be a natural extension. Greater inter-individual variability in late life is a common feature of brain ageing [25].

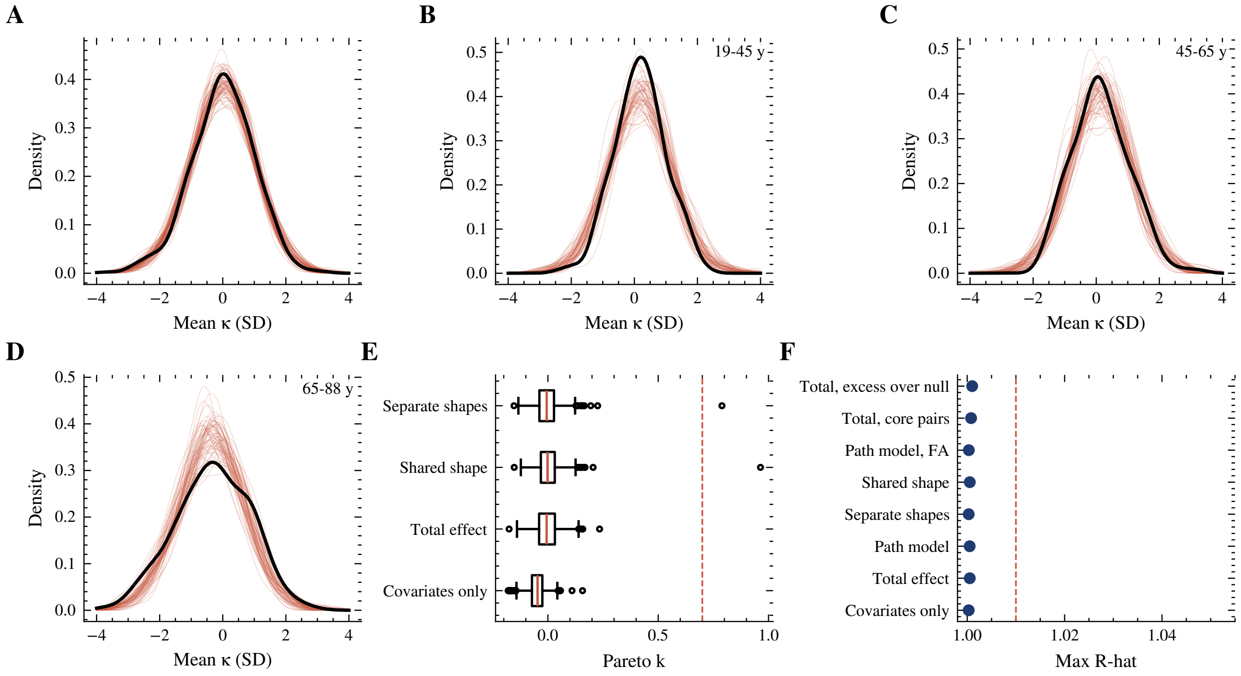

**Figure B6:** Model checks. (A) Posterior predictive densities of mean curvature (thin lines, replicated data) against the observed density (black) for the total-effect model, and (B–D) the same within age tertiles. (E) Pareto $k$ diagnostics of the leave-one-out estimates (dashed line, 0.7). (F) Largest $\hat{R}$ of every model (dashed line, 1.01).

### Annex C. Supplementary figures and tables

#### C1 Supplementary figures

##### C1A Cohort and tractogram descriptors

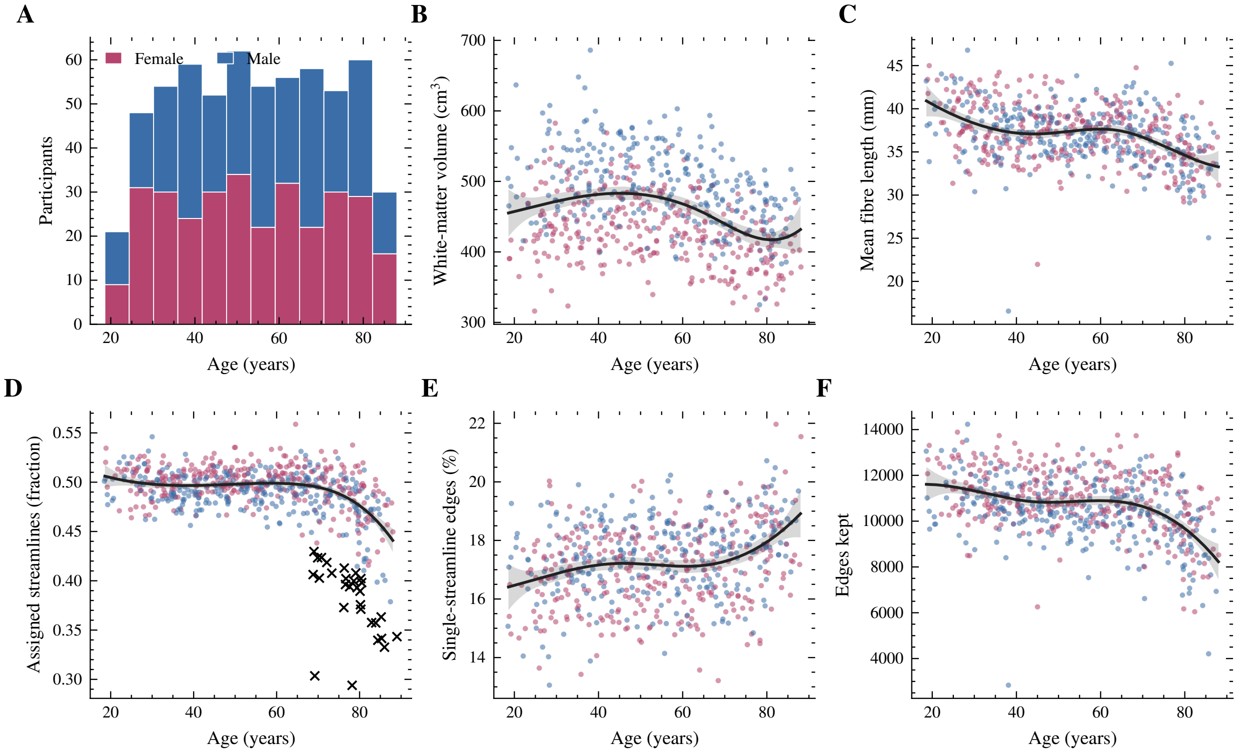

**Figure C1:** Cohort and tractogram descriptors across the adult lifespan. (A) Age distribution by sex. (B) Cerebral white-matter volume, (C) mean streamline length weighted by the half-A SIFT2 weights, (D) fraction of the five million streamlines assigned to a pair of cortical parcels (crosses: 29 participants excluded by the tracking quality control, robust $z$ below $-3$ relative to the age trend), (E) percentage of connected parcel pairs supported by a single streamline and (F) number of edges supported by at least two streamlines, each against age. Points are participants (female in rose, male in blue); black lines are cubic B-spline fits with 95% confidence bands.

#### C1B The evaluation pair set

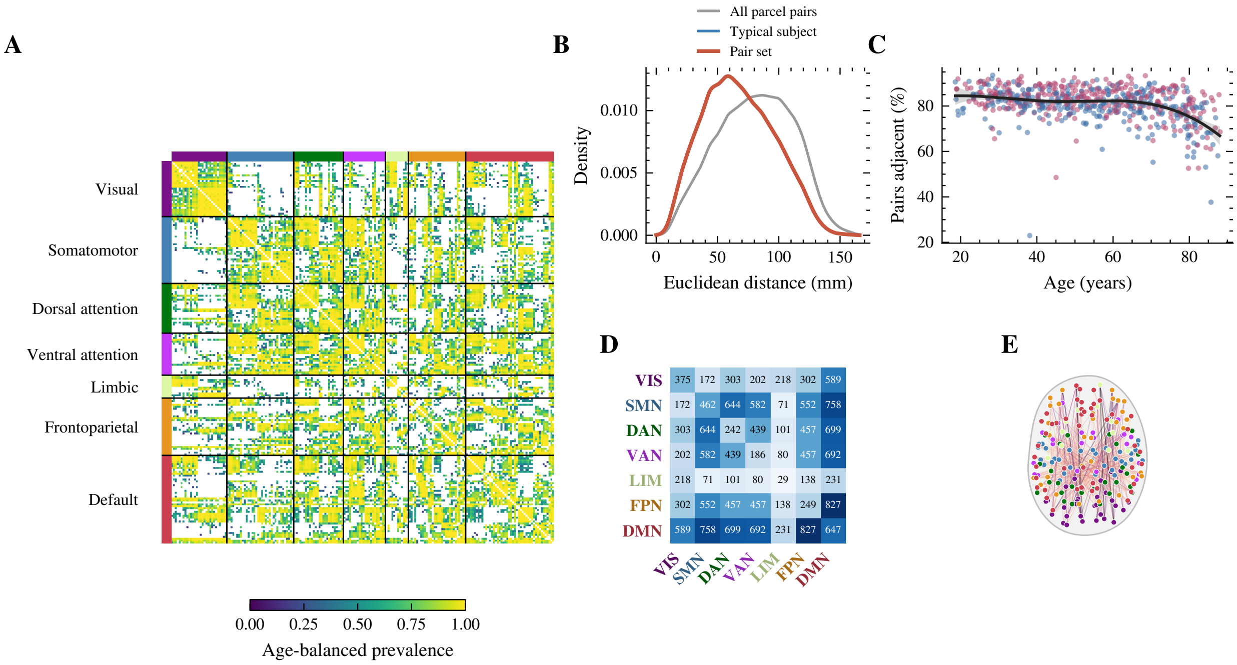

**Figure C2:** The evaluation pair set. (A) Euclidean distance distribution of all parcel pairs, of the edges of a typical participant and of the pair set, which reproduces the length profile of individual connectomes. (B) Pair set ordered by network, coloured by the age-balanced prevalence of each pair (white: pair not in the set); coloured bars mark the seven networks. (C) Percentage of the pair set that is a direct edge in each participant against age; pairs that are not directly connected keep a defined curvature through geodesic distances. (D) Number of pairs per network block. (E) Axial projection of the longest 5% of pairs, coloured by distance; nodes coloured by network.

### C1C The curvature landscape

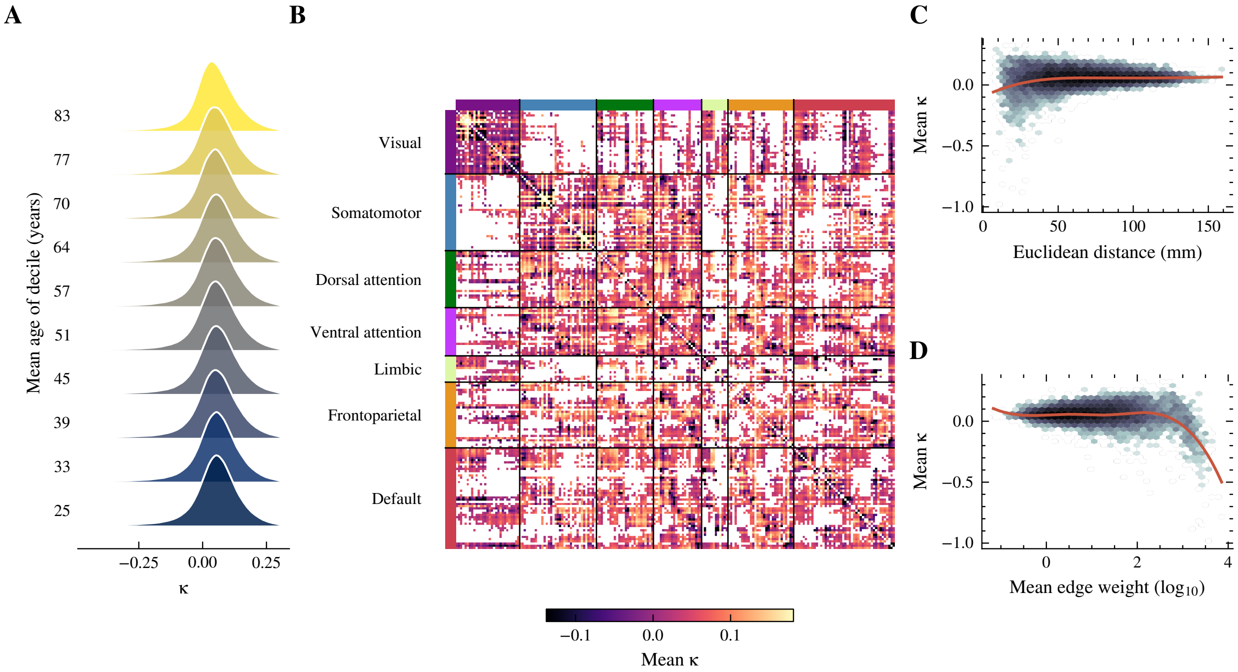

**Figure C3:** Curvature of the structural connectome. (A) Distribution of Ollivier–Ricci curvature over the pair set, averaged within age deciles (bottom: youngest). (B) Group-mean curvature per pair, ordered by network (white: pair not in the set); coloured bars mark the seven networks. (C) Mean curvature against Euclidean distance and (D) against mean edge weight, with B-spline trends.

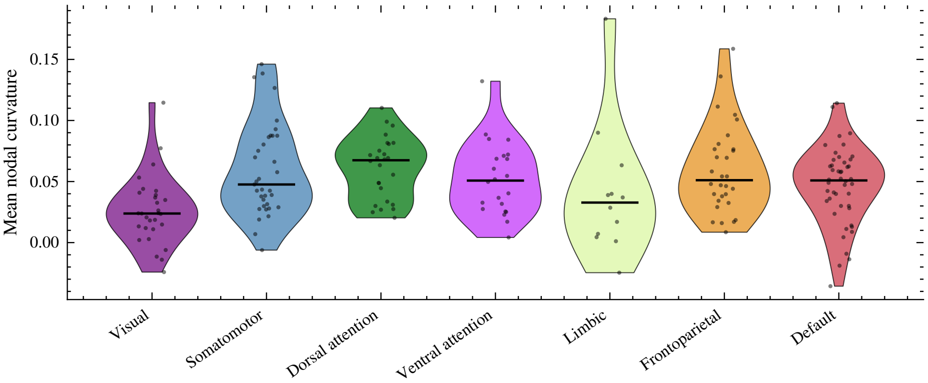

**Figure C4:** Group-mean nodal curvature (mean over the pairs of the evaluation set incident to each parcel) by canonical network. Points are parcels; horizontal bars are medians. VIS visual, SMN somatomotor, DAN dorsal attention, VAN ventral attention, LIM limbic, FPN frontoparietal, DMN default mode.

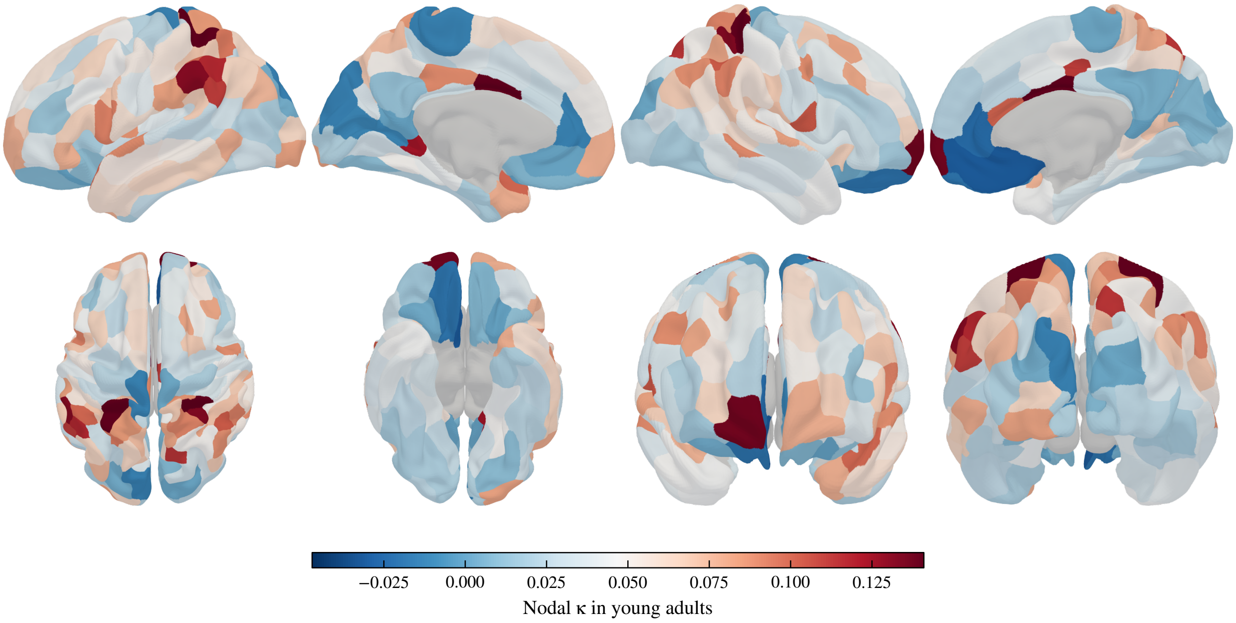

**Figure C5:** Nodal curvature in the youngest 15% of participants, on the colour map of the main topography figure centred on the median parcel (red, above; blue, below). Views, left to right and top to bottom: left lateral, left medial, right lateral, right medial, superior, inferior, anterior and posterior. Grey: medial wall.

#### C1D Pairs with the strongest age effect

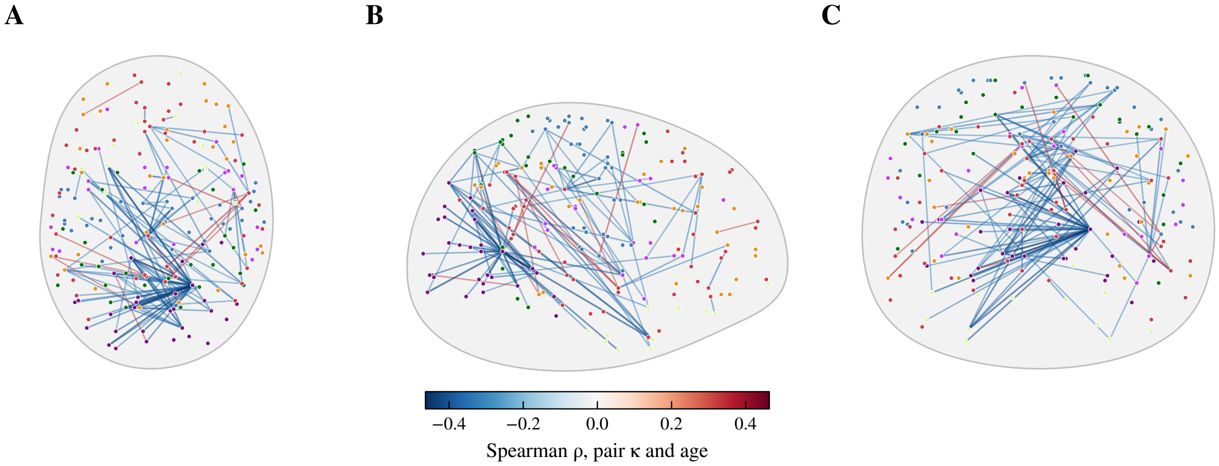

**Figure C6:** Pairs of the evaluation set with the strongest correlation between curvature and age (top 1%, 107 pairs) in (A) axial, (B) sagittal and (C) coronal projections; blue, curvature decreases with age; red, increases. Nodes coloured by canonical network.

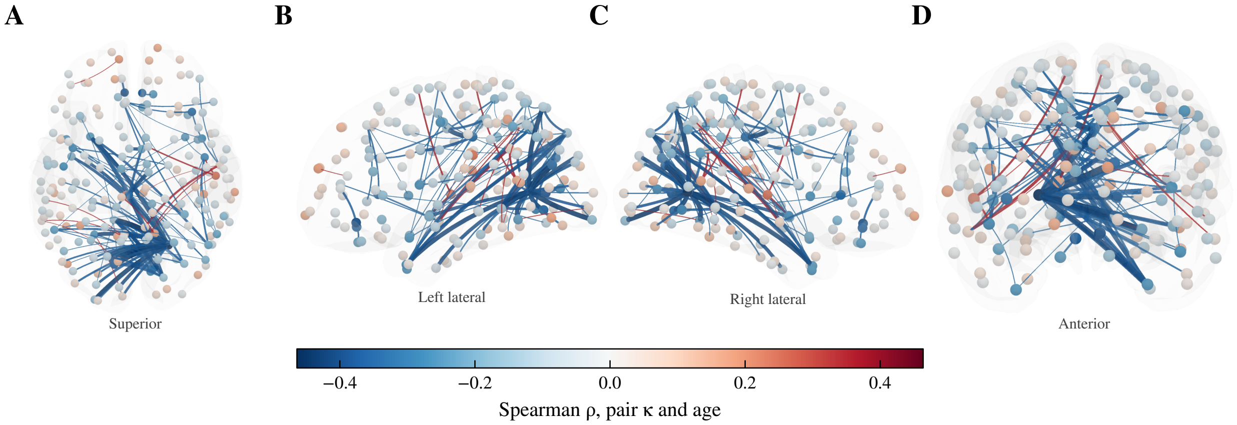

**Figure C7:** Three-dimensional view of the pairs with the strongest correlation between curvature and age (top 1% of the evaluation set): tubes are pairs coloured by the correlation, spheres are parcels coloured by their nodal correlation, inside a transparent cortical hull. (A) Superior, (B) left lateral, (C) right lateral and (D) anterior views.

### C2 Supplementary tables

#### C2A Pair set and spatial distribution

**Table C1:** Properties of the evaluation pair set.

| Property | Value |
|---|---:|
| Pairs in the evaluation set | 10704 |
| Intra- / inter-hemispheric | 6982 / 3722 |
| Share of all parcel pairs | 53.8% |
| Euclidean distance, median [IQR] (mm) | 65.6 [45.4, 88.4] |
| Pairs adjacent in a subject, median (range) | 81.9% (23.1-93.4%) |
| Overlap with unbalanced consensus (Jaccard) | 0.999 |

**Table C2:** Parcels whose nodal curvature correlated with age at a false discovery rate below 5% (84 of 200; 64 negative, 20 positive), with the canonical network of each parcel. $\rho$, Spearman correlation; $q$, Benjamini–Hochberg adjusted over 200 parcels.

| Parcel | Network | Hemisphere | Direction | $\rho$ | $q$ |
|---|---|---|---|---:|---:|
| RH-Vis 10 | VIS | RH | Negative | $-0.462$ | $< 0.001$ |
| LH-Vis 10 | VIS | LH | Negative | $-0.386$ | $< 0.001$ |
| LH-Vis 4 | VIS | LH | Negative | $-0.356$ | $< 0.001$ |
| LH-Vis 12 | VIS | LH | Negative | $-0.347$ | $< 0.001$ |
| RH-Vis 13 | VIS | RH | Negative | $-0.316$ | $< 0.001$ |
| RH-Vis 4 | VIS | RH | Negative | $-0.289$ | $< 0.001$ |
| RH-Vis 9 | VIS | RH | Negative | $-0.272$ | $< 0.001$ |
| LH-Vis 1 | VIS | LH | Negative | $-0.244$ | $< 0.001$ |
| LH-Vis 5 | VIS | LH | Negative | $-0.160$ | $< 0.001$ |
| LH-Vis 6 | VIS | LH | Negative | $-0.140$ | 0.002 |
| RH-Vis 15 | VIS | RH | Negative | $-0.138$ | 0.002 |
| RH-Vis 14 | VIS | RH | Negative | $-0.127$ | 0.006 |
| LH-Vis 14 | VIS | LH | Negative | $-0.097$ | 0.040 |
| RH-Vis 3 | VIS | RH | Negative | $-0.096$ | 0.042 |

Table C2 (continued)

| Parcel | Network | Hemisphere | Direction | $\rho$ | $q$ |
| --- | --- | --- | --- | --- | --- |
| LH-SomMot 7 | SMN | LH | Negative | $-0.252$ | $< 0.001$ |
| LH-SomMot 8 | SMN | LH | Negative | $-0.211$ | $< 0.001$ |
| RH-SomMot 13 | SMN | RH | Negative | $-0.189$ | $< 0.001$ |
| RH-SomMot 11 | SMN | RH | Negative | $-0.164$ | $< 0.001$ |
| RH-SomMot 8 | SMN | RH | Negative | $-0.147$ | 0.001 |
| LH-SomMot 6 | SMN | LH | Negative | $-0.123$ | 0.007 |
| RH-SomMot 3 | SMN | RH | Negative | $-0.118$ | 0.010 |
| LH-SomMot 1 | SMN | LH | Negative | $-0.112$ | 0.016 |
| LH-SomMot 3 | SMN | LH | Negative | $-0.101$ | 0.033 |
| RH-Post 8 | DAN | RH | Negative | $-0.175$ | $< 0.001$ |
| LH-Post 8 | DAN | LH | Negative | $-0.140$ | 0.002 |
| RH-Post 5 | DAN | RH | Negative | $-0.127$ | 0.006 |
| RH-Post 6 | DAN | RH | Negative | $-0.122$ | 0.008 |
| LH-Post 7 | DAN | LH | Negative | $-0.103$ | 0.029 |
| RH-FrOperIns 3 | VAN | RH | Negative | $-0.339$ | $< 0.001$ |
| RH-FrOperIns 2 | VAN | RH | Negative | $-0.273$ | $< 0.001$ |
| LH-FrOperIns 3 | VAN | LH | Negative | $-0.264$ | $< 0.001$ |
| RH-FrOperIns 4 | VAN | RH | Negative | $-0.264$ | $< 0.001$ |
| RH-FrOperIns 1 | VAN | RH | Negative | $-0.209$ | $< 0.001$ |
| RH-Med 2 | VAN | RH | Negative | $-0.203$ | $< 0.001$ |
| LH-FrOperIns 1 | VAN | LH | Negative | $-0.197$ | $< 0.001$ |
| LH-FrOperIns 2 | VAN | LH | Negative | $-0.157$ | $< 0.001$ |
| RH-Med 1 | VAN | RH | Negative | $-0.146$ | 0.001 |
| LH-Med 2 | VAN | LH | Negative | $-0.136$ | 0.003 |
| LH-TempPole 3 | LIM | LH | Negative | $-0.246$ | $< 0.001$ |
| LH-TempPole 4 | LIM | LH | Negative | $-0.243$ | $< 0.001$ |
| RH-TempPole 1 | LIM | RH | Negative | $-0.241$ | $< 0.001$ |
| RH-OFC 1 | LIM | RH | Negative | $-0.233$ | $< 0.001$ |
| LH-OFC 2 | LIM | LH | Negative | $-0.151$ | $< 0.001$ |
| LH-Par 1 | FPN | LH | Negative | $-0.212$ | $< 0.001$ |
| RH-Cing 2 | FPN | RH | Negative | $-0.211$ | $< 0.001$ |
| RH-PFCv 1 | FPN | RH | Negative | $-0.182$ | $< 0.001$ |
| RH-Par 1 | FPN | RH | Negative | $-0.168$ | $< 0.001$ |
| RH-PFCmp 1 | FPN | RH | Negative | $-0.150$ | $< 0.001$ |
| RH-Par 2 | FPN | RH | Negative | $-0.119$ | 0.010 |
| LH-Par 2 | FPN | LH | Negative | $-0.109$ | 0.020 |
| LH-Cing 2 | FPN | LH | Negative | $-0.101$ | 0.032 |
| RH-Par 3 | FPN | RH | Negative | $-0.101$ | 0.033 |
| LH-PFC 2 | DMN | LH | Negative | $-0.394$ | $< 0.001$ |
| RH-PFCdPFCm 1 | DMN | RH | Negative | $-0.351$ | $< 0.001$ |
| LH-pCunPCC 3 | DMN | LH | Negative | $-0.337$ | $< 0.001$ |
| RH-Par 2 | DMN | RH | Negative | $-0.213$ | $< 0.001$ |
| RH-Par 3 | DMN | RH | Negative | $-0.205$ | $< 0.001$ |
| RH-PFCdPFCm 3 | DMN | RH | Negative | $-0.195$ | $< 0.001$ |
| RH-Par 1 | DMN | RH | Negative | $-0.180$ | $< 0.001$ |
| LH-Par 4 | DMN | LH | Negative | $-0.147$ | 0.001 |
| LH-PHC 1 | DMN | LH | Negative | $-0.127$ | 0.006 |
| LH-PFC 8 | DMN | LH | Negative | $-0.106$ | 0.024 |
| LH-Temp 3 | DMN | LH | Negative | $-0.097$ | 0.041 |

Table C2 (continued)

| Parcel | Network | Hemisphere | Direction | $\rho$ | $q$ |
| --- | --- | --- | --- | ---: | ---: |
| RH-PFCv 1 | DMN | RH | Negative | $-0.094$ | 0.048 |
| RH-Vis 2 | VIS | RH | Positive | $+0.102$ | 0.031 |
| LH-Vis 2 | VIS | LH | Positive | $+0.103$ | 0.029 |
| RH-Vis 11 | VIS | RH | Positive | $+0.120$ | 0.009 |
| LH-Vis 3 | VIS | LH | Positive | $+0.159$ | $< 0.001$ |
| LH-SomMot 2 | SMN | LH | Positive | $+0.131$ | 0.004 |
| RH-SomMot 2 | SMN | RH | Positive | $+0.157$ | $< 0.001$ |
| RH-SomMot 4 | SMN | RH | Positive | $+0.180$ | $< 0.001$ |
| RH-SomMot 1 | SMN | RH | Positive | $+0.239$ | $< 0.001$ |
| LH-Post 1 | DAN | LH | Positive | $+0.126$ | 0.006 |
| LH-Post 6 | DAN | LH | Positive | $+0.165$ | $< 0.001$ |
| RH-OFC 3 | LIM | RH | Positive | $+0.145$ | 0.001 |
| LH-pCun 1 | FPN | LH | Positive | $+0.119$ | 0.010 |
| RH-Cing 1 | FPN | RH | Positive | $+0.150$ | $< 0.001$ |
| LH-Cing 1 | FPN | LH | Positive | $+0.234$ | $< 0.001$ |
| LH-pCunPCC 2 | DMN | LH | Positive | $+0.107$ | 0.022 |
| RH-PFCdPFCm 4 | DMN | RH | Positive | $+0.116$ | 0.012 |
| LH-PFC 9 | DMN | LH | Positive | $+0.128$ | 0.005 |
| LH-pCunPCC 1 | DMN | LH | Positive | $+0.141$ | 0.002 |
| RH-pCunPCC 1 | DMN | RH | Positive | $+0.160$ | $< 0.001$ |
| LH-PFC 7 | DMN | LH | Positive | $+0.177$ | $< 0.001$ |

**Table C3:** Spearman correlation between age and mean curvature within (7) and between (21) canonical networks over the pairs of the evaluation set. $q$ values are Benjamini–Hochberg adjusted over the 28 blocks.

| Block | Type | Pairs | $\rho$ | p | q (FDR) |
|---|---|---:|---:|---:|---:|
| VIS-VIS | within | 375 | -0.302 | $< 0.001$ | $< 0.001$ |
| VIS-SMN | between | 172 | -0.011 | 0.791 | 0.820 |
| VIS-DAN | between | 303 | -0.073 | 0.074 | 0.122 |
| VIS-VAN | between | 202 | -0.273 | $< 0.001$ | $< 0.001$ |
| VIS-LIM | between | 218 | -0.135 | $< 0.001$ | 0.002 |
| VIS-FPN | between | 302 | -0.065 | 0.112 | 0.174 |
| VIS-DMN | between | 589 | -0.02 | 0.623 | 0.698 |
| SMN-SMN | within | 462 | 0.013 | 0.754 | 0.812 |
| SMN-DAN | between | 644 | -0.084 | 0.040 | 0.069 |
| SMN-VAN | between | 582 | -0.247 | $< 0.001$ | $< 0.001$ |
| SMN-LIM | between | 71 | -0.292 | $< 0.001$ | $< 0.001$ |
| SMN-FPN | between | 552 | -0.001 | 0.976 | 0.976 |
| SMN-DMN | between | 758 | -0.098 | 0.016 | 0.038 |
| DAN-DAN | within | 242 | -0.054 | 0.181 | 0.266 |
| DAN-VAN | between | 439 | -0.246 | $< 0.001$ | $< 0.001$ |
| DAN-LIM | between | 101 | -0.088 | 0.031 | 0.057 |
| DAN-FPN | between | 457 | -0.048 | 0.236 | 0.330 |
| DAN-DMN | between | 699 | -0.089 | 0.029 | 0.057 |
| VAN-VAN | within | 186 | -0.266 | $< 0.001$ | $< 0.001$ |
| VAN-LIM | between | 80 | -0.306 | $< 0.001$ | $< 0.001$ |
| VAN-FPN | between | 457 | -0.211 | $< 0.001$ | $< 0.001$ |
| VAN-DMN | between | 692 | -0.217 | $< 0.001$ | $< 0.001$ |
| LIM-LIM | within | 29 | -0.194 | $< 0.001$ | $< 0.001$ |
| LIM-FPN | between | 138 | 0.024 | 0.555 | 0.647 |
| LIM-DMN | between | 231 | -0.09 | 0.027 | 0.057 |
| FPN-FPN | within | 249 | 0.027 | 0.512 | 0.624 |
| FPN-DMN | between | 827 | -0.047 | 0.248 | 0.330 |
| DMN-DMN | within | 647 | 0.03 | 0.468 | 0.595 |

VIS visual, SMN somatomotor, DAN dorsal attention, VAN ventral attention, LIM limbic, FPN frontoparietal, DMN default mode.

#### C2B Trajectory shape and model diagnostics

**Table C4:** Trajectory shape of curvature relative to fibre bundle capacity (FBC). HDI, highest density interval; ELPD, expected log predictive density.

| Quantity | Mean [95% HDI] (years) |
|---|---:|
| Half-change age, curvature | 77.5 [71.7, 82.2] |
| Half-change age, FBC | 61.0 [55.2, 66.3] |
| Difference, curvature minus FBC | 16.5 [8.2, 24.0] |
| Gain of the shared shape (SD per SD) | 0.50 [0.33, 0.66] |
| ELPD, separate minus shared | 12.9 (SE 5.9) |

**Table C5:** Sampler diagnostics of every model (four chains, 2,000 warm-up and 6,000 retained draws each, target acceptance 0.99). ESS, bulk effective sample size.

| Model | Max R-hat | Min ESS | Divergences | Run time (s) |
| --- | ---: | ---: | ---: | ---: |
| Covariates only | 1.0 | 15448 | 0 | 27 |
| Total effect | 1.001 | 7691 | 0 | 505 |
| Path model | 1.001 | 9029 | 0 | 2461 |
| Separate shapes | 1.0 | 10013 | 0 | 814 |
| Shared shape | 1.001 | 7569 | 0 | 627 |
| Path model, FA | 1.0 | 10453 | 0 | 2438 |
| Total, core pairs | 1.001 | 6462 | 50 | 224 |
| Total, excess over null | 1.001 | 7627 | 0 | 559 |

**Table C6:** Model comparison by Pareto-smoothed importance-sampling leave-one-out cross-validation. ELPD, expected log predictive density; the shape models are scored on both outcomes jointly.

| Model | ELPD (SE) | Effective parameters | Pareto k $>$ 0.7 |
| --- | ---: | ---: | ---: |
| Covariates only | -836.3 (18.9) | 4.3 | 0 |
| Total effect | -804.3 (18.3) | 8.8 | 0 |
| Shared shape | -1514.5 (30.3) | 16.3 | 1 |
| Separate shapes | -1501.6 (30.1) | 20.8 | 1 |
| Age smooth minus covariates only | 32.0 (9.3) | - | - |
| Separate minus shared shape | 12.9 (5.9) | - | - |

[11] Alexander Schaefer, Ru Kong, Evan M. Gordon, Timothy O. Laumann, Xi-Nian Zuo, Avram J. Holmes, Simon B. Eickhoff, and B. T. Thomas Yeo. Local-global parcellation of the human

cerebral cortex from intrinsic functional connectivity MRI. *Cerebral Cortex*, 28(9):3095–3114, 2018. doi: 10.1093/cercor/bhx179.

[12] B. T. Thomas Yeo, Fenna M. Krienen, Jorge Sepulcre, Mert R. Sabuncu, Danial Lashkari, Marisa Hollinshead, Joshua L. Roffman, Jordan W. Smoller, Lilla Zöllei, Jonathan R. Polimeni, Bruce Fischl, Hesheng Liu, and Randy L. Buckner. The organization of the human cerebral cortex estimated by intrinsic functional connectivity. *Journal of Neurophysiology*, 106(3):1125–1165, 2011. doi: 10.1152/jn.00338.2011.

[13] Mark Jenkinson and Stephen Smith. A global optimisation method for robust affine registration of brain images. *Medical Image Analysis*, 5(2):143–156, 2001. doi: 10.1016/S1361-8415(01)00036-6.

[14] Thijs Dhollander, David Raffelt, and Alan Connelly. Unsupervised 3-tissue response function estimation from single-shell or multi-shell diffusion MR data without a co-registered T1 image. In *Proceedings of the ISMRM Workshop on Breaking the Barriers of Diffusion MRI*, page 5, 2016.

[15] Ben Jeurissen, Jacques-Donald Tournier, Thijs Dhollander, Alan Connelly, and Jan Sijbers. Multi-tissue constrained spherical deconvolution for improved analysis of multi-shell diffusion MRI data. *NeuroImage*, 103:411–426, 2014. doi: 10.1016/j.neuroimage.2014.07.061.

[16] J-Donald Tournier, Fernando Calamante, and Alan Connelly. Improved probabilistic streamlines tractography by 2nd order integration over fibre orientation distributions. In *Proceedings of the International Society for Magnetic Resonance in Medicine*, volume 18, page 1670, 2010.

[22] Rémi Flamary, Nicolas Courty, Alexandre Gramfort, Mokhtar Z. Alaya, Aurélie Boisbunon, Stanislas Chambon, Laetitia Chapel, Adrien Corenflos, Kilian Fatras, Nemo Fournier, Léo Gautheron, Nathalie T. H. Gayraud, Hicham Janati, Alain Rakotomamonjy, Ievgen Redko,

Antoine Rolet, Antony Schutz, Vivien Seguy, Danica J. Sutherland, Romain Tavenard, Alexander Tong, and Titouan Vayer. POT: Python optimal transport. *Journal of Machine Learning Research*, 22(78):1–8, 2021.

[23] Micaela Y. Chan, Denise C. Park, Neil K. Savalia, Steven E. Petersen, and Gagan S. Wig. Decreased segregation of brain systems across the healthy adult lifespan. *Proceedings of the National Academy of Sciences*, 111(46):E4997–E5006, 2014. doi: 10.1073/pnas.1415122111.

[24] Linda Geerligs, Remco J. Renken, Emi Saliasi, Natasha M. Maurits, and Monicque M. Lorist. A brain-wide study of age-related changes in functional connectivity. *Cerebral Cortex*, 25(7): 1987–1999, 2015. doi: 10.1093/cercor/bhu012.

[25] R. A. I. Bethlehem, J. Seidlitz, S. R. White, et al. Brain charts for the human lifespan. *Nature*, 604:525–533, 2022. doi: 10.1038/s41586-022-04554-y.
